# System-specific effective connectivity in human cortico-habenular-monoaminergic circuits at rest

**DOI:** 10.64898/2026.12.03.771046

**Authors:** A Surroca-López, P-H Kung, MD Greaves, LJ Hudson, F Medina-Osuna, BJ Harrison, CG Davey, KL Felmingham, RM Brown, P Sumithran, RK Glarin, BA Moffat, I Martínez-Zalacaín, P Chavarría-Elizondo, A Juaneda-Seguí, V De la Peña-Arteaga, C Saiz-Masvidal, MA Fullana, T Steward, C Soriano-Mas

## Abstract

Sitting at the interface between forebrain and brainstem circuits, the habenula is strategically positioned to regulate motivated and adaptive behavior. Anatomical tracing studies in rodents and task-based neuroimaging studies in humans support a top-down, possibly sex-dependent organization of habenular circuits, in which the habenula relays cortical influence to regulate monoaminergic nuclei, including the locus coeruleus (LC), dorsal raphe, ventral tegmental area and substantia nigra. We hypothesized that this organization is maintained at rest, with differences across monoaminergic systems. The anterior cingulate cortex (ACC), a major cortical input to the habenula, is implicated in reward processing and mood disorders. Using spectral dynamic causal modeling of resting-state fMRI from healthy men and women in 7T discovery and 3T replication cohorts (n = 50 each), we examined effective connectivity in a priori circuits linking the ACC and habenula with each monoaminergic nucleus, and in exploratory circuits with cortical nodes identified by whole-brain moderation analysis. Here we show that relative strengths of circuit connections differed across monoaminergic systems and that habenular influences on most monoaminergic nuclei were weak, reproducibly across cohorts. Comparing alternative circuit pathways did not favor the habenula as a relay of cortical influence. Preliminary sex-related effects emerged primarily in habenula–LC interactions. These findings reveal a monoaminergic system-dependent organization of cortico-habenular-monoaminergic circuits at rest, suggest that habenular regulation of monoaminergic output may be mainly recruited by behavioral demands, and provide a reference for investigating circuit alterations in clinical populations and their modulation by treatments such as ketamine.

**Significance Statement:** The habenula is a small brain structure that regulates monoaminergic nuclei and is implicated in depression. Animal models and human task-based studies suggest that the habenula relays cortical signals to regulate these nuclei, but whether this organization holds at rest is unknown. Using effective connectivity modeling of resting-state ultra-high-field fMRI, replicated in an independent cohort, we show that cortico-habenular-monoaminergic circuits differ across monoaminergic systems, that the habenula is not favored as a relay of cortical signals, and that its influence on most monoaminergic nuclei is weak. Habenular control of monoaminergic output may therefore be engaged mainly by behavioral demands. These findings provide a reference for studying these circuits in psychiatric disorders and mechanisms of action of antidepressant drugs like ketamine.

## Introduction

Originally characterized as the “anti-reward” center of the brain (Matsumoto & Hikosaka, 2007), the habenula has been implicated in aversive processing, threat monitoring, behavioral inhibition, learning, and memory across species, including humans (Groos & Helmchen, 2024; Surroca-López et al., 2026). Sitting at the interface between forebrain and brainstem circuits (Roman et al., 2020; Sutherland, 1982), the habenula is strategically positioned to regulate motivated and adaptive behavior by integrating information about the external environment and internal states (Hones & Mizumori, 2022).

Through the stria medullaris, the habenula receives cortical, limbic, hypothalamic and basal ganglia inputs, and through the fasciculus retroflexus it projects to brainstem monoaminergic nuclei, including the locus coeruleus (LC), dorsal raphe (DR), ventral tegmental area (VTA) and substantia nigra (SN) (Herkenham & Nauta, 1977, 1979; Quina et al., 2015). In animal models, the habenula regulates these nuclei differently, with direct excitatory projections to all four (Dodis et al., 2025; Hu et al., 2020) and indirect inhibitory effects on the DR, VTA and SN through the GABAergic rostromedial tegmental nucleus (Hong et al., 2011; Hu et al., 2020; Jhou et al., 2009). Part of this regulation may originate in the cortex, with reward and non-reward signals conveyed to the monoaminergic nuclei through the habenula (Rolls, 2019).

Among cortical inputs, the anterior cingulate cortex (ACC) is particularly relevant. Direct ACC–habenula projections have been described in rodents (Kim & Lee, 2012), and human tractography work has identified a corresponding white-matter connection (Vadovičová, 2014). This pathway has been implicated in mood disorders (Fortin et al., 2025), with increased ACC–habenula connectivity in treatment-resistant depression (Luan et al., 2019) and antidepressant-like effects following inhibition of this pathway in mice (Lin et al., 2022).

Habenular circuitry may differ by sex. In humans, tractography shows more extensive habenular white-matter connections in women than in men (Hitti et al., 2022). In rodents, sex differences have been described in forebrain inputs to the habenula (Liu et al., 2022), in habenula-evoked inhibition of midbrain dopamine neurons (Bell et al., 2023), and in habenular outputs to the LC (P. Sun et al., 2020). Yet, sex is rarely examined in habenula research (Cameron et al., 2024).

Hudson et al. (2026) recently showed that, during learning and decision-making, feedback valence modulates the influence of the ACC on the habenula, and of the habenula on the VTA and DR. Together with studies in animal models (Groos & Helmchen, 2024; Hu et al., 2020) and other task-based fMRI studies (Surroca-López et al., 2026), evidence supports a top-down organization in which the habenula relays cortical influence to monoaminergic nuclei. However, resting-state studies have so far only examined cortico-habenular and habenula-monoaminergic connectivity separately (Ely et al., 2019; Hétu et al., 2016; Torrisi et al., 2017). Whether this organization is present at rest, and whether it is conserved across monoaminergic systems, is therefore unknown. Its characterization at rest would provide a reference for interpreting its modulation during task and its alterations in psychiatric disorders. Addressing a limitation of conventional functional connectivity, spectral dynamic causal modeling (spDCM) can establish the direction of influences between regions (i.e., effective connectivity) by fitting a generative model of neuronal interactions to the cross-spectral density of resting-state fMRI signals (Friston et al., 2014).

Here, we examined cortico-habenular-monoaminergic effective connectivity in healthy men and women from a 7T discovery cohort and an independent 3T replication cohort (n = 50 each). We hypothesized that the habenula relays cortical influence to the monoaminergic nuclei, and that this influence differs across monoaminergic systems, given their distinct habenular pathways. We first examined a priori circuits linking the ACC and habenula with each monoaminergic nucleus. To study cortical regions beyond the ACC, we additionally used a whole-brain moderation analysis to identify cortical regions whose coupling with a monoaminergic nucleus depended on habenula activity. Sex differences were examined in all circuits. Finally, we tested whether the habenula relays cortical influence by comparing alternative pathways within these circuits.

## Methods

Cortico-habenular-monoaminergic effective connectivity at rest was characterized in two sets of circuits, first in a 7T discovery cohort and then in a 3T replication cohort. The first set was defined a priori and linked the ACC and habenula with each of four monoaminergic nuclei. The second set was derived from an exploratory whole-brain moderation analysis that identified cortical regions whose coupling with monoaminergic nuclei depended on habenula activity. In every circuit, sex differences in effective connectivity were estimated. Four serial motifs, representing alternative circuit pathways, were compared to assess whether a habenular relay of cortical influence to the monoaminergic nuclei was favored.

### Participants

#### Discovery cohort (7T)

For our discovery cohort, we recruited healthy adults from the community (Melbourne, Australia) via online advertisements. Inclusion criteria included: (1) being aged 18–40 years; (2) having no MRI contraindications (e.g., pregnancy, metallic implants, or claustrophobia); (3) willingness to comply with the scanning center’s health and safety policies; (4) fluency in written and verbal English; and (5) capacity to comply with study instructions. Participants were excluded if they (1) had a diagnosis of any mental disorder at the time of study participation; (2) had a past history of eating disorders, psychotic disorders, obsessive-compulsive disorder, or bipolar disorder based on the Mini International Neuropsychiatric Interview (MINI, English version 7.0.2; Sheehan et al., 1998) for the Diagnostic and Statistical Manual of Mental Disorders, fifth edition (DSM-5; American Psychiatric Association, 2013); (3) had major hearing or sight difficulties; or (4) had a medical or neurological condition for which they were on medication.

All participants provided written informed consent and attended one testing session at the Melbourne Brain Centre Imaging Unit (The University of Melbourne, Parkville, Victoria, Australia). This study was approved by the University of Melbourne Human Research Ethics Committee (HREC 22347, 2056265). The final sample comprised 50 healthy adults (25 female, 25 male; mean age = 26.1 ± 5.3 years, range 18–39; 47 right-handed, 3 left-handed). Age did not differ significantly between females and males (two-sample t-test, p > 0.05). Data were collected between October 2022 and October 2023.

#### Replication cohort (3T)

An independent cohort was drawn from a prospective longitudinal study at Hospital de Bellvitge (Barcelona, Spain) described elsewhere (De la Peña-Arteaga et al., 2024). From this dataset, 50 representative participants were selected to form an independent replication group that was matched to the 7T discovery cohort for age and sex (25 female, 25 male; mean age = 26.1 ± 5.3 years, range 19-36). Age did not differ significantly between females and males (two-sample t-test, p > 0.05). Inclusion criteria included: (1) being aged 18-36 years; and (2) having no MRI contraindications. Participants were excluded if they (1) had a current or past severe medical disorder; (2) were taking psychoactive medication; (3) had a current or past mental disorder based on the Spanish version of the MINI (Sheehan et al., 1998), administered by a medical doctor during a telephone interview; or (4) reported current substance use, except occasional alcohol consumption, recreational drug use or smoking. All procedures were approved by the Research and Ethics Committee at Hospital de Bellvitge. Data were collected between October 2018 and March 2021.

Demographic characteristics for both cohorts are summarized in Table 1.

**Table 1.** Sample characteristics and acquisition parameters for the 7T discovery and 3T replication cohorts.

| Characteristic | 7T discovery cohort | 3T replication cohort |
|---|---|---|
| N | 50 | 50 |
| Sex | 25 F / 25 M | 25 F / 25 M |
| Age (years) | 26.1 ± 5.3 (18–39) | 26.1 ± 5.3 (19–36) |
| Age, females | 24.8 ± 5.4 (18–39) | 24.8 ± 5.4 (19–36) |
| Age, males | 27.4 ± 5.0 (18–38) | 27.4 ± 5.0 (19–36) |
| Site | Melbourne Brain Centre, Australia | Hospital de Bellvitge, Spain |
| Scanner | 7T Siemens (8Tx/32Rx) | 3T Philips Ingenia (32ch) |
| TR | 0.8 s | 2.0 s |
| Structural voxel size | 0.75 mm isotropic | 0.75 mm isotropic |
| Functional voxel size | 1.6 mm isotropic | 3.0 mm isotropic |
| Number of volumes | 400 (~5 min 20 s) | 240 (8 min) |
| Physiological regressors | 18 (14 RETROICOR + 2 RRF + 2 CRF) | 2 (HR*CRF + SpO<sub>2</sub>) |
| *Habenula ROI volume at functional resolution (2 mm MNI), mm<sup>3</sup>* |  |  |
| Bilateral | 56 (40–80) | 48 (24–72) |
| Left | 24 (16–40) | 24 (8–32) |
| Right | 32 (24–48) | 24 (8–40) |

### MRI data acquisition

Imaging for the discovery cohort was performed on a 7-Tesla research MRI scanner (Siemens Healthcare, Erlangen, Germany) equipped with an 8Tx/32Rx head coil (Nova Medical Inc., Wilmington, MA, USA) at the Melbourne Brain Centre Imaging Unit. Standard foam pads were used to minimize head movement. High-resolution T1-weighted anatomical images were acquired using the first echo from a multi-echo MP2RAGE sequence (H. Sun et al., 2020) with UNI-DEN reconstruction (0.75 mm isotropic; TR = 4500 ms; TE = 2.21/4.21/6.15/8.14 ms; inversion times = 700/2700 ms; flip angles = 6°/7°; 224 axial slices). A single resting-state BOLD fMRI run was acquired using a multiband (factor = 6) and GRAPPA (R = 2) accelerated GE-EPI sequence in the steady state (Moeller et al., 2010): TR = 800 ms; TE = 22.2 ms; flip angle = 45°; 1.6 mm isotropic; 84 interleaved axial slices; 400 volumes (∼5 min 20 s). During scanning, participants were instructed to remain in a relaxed wakeful state while viewing a white fixation cross against a black background. Concurrent cardiac (pulse oximeter) and respiratory (belt) signals were sampled at 50 Hz using the physiological logging of the CMRR multiband sequence (Center for Magnetic Resonance Research, University of Minnesota).

Imaging for the replication cohort was performed on a 3-Tesla Ingenia MRI scanner (Philips Healthcare, Best, The Netherlands) equipped with a 32-channel phased-array head coil at Hospital de Bellvitge. A high-resolution T1-weighted scan was acquired using a 3D fast-spoiled gradient inversion-recovery sequence (0.75 mm isotropic; TR = 10.43 ms; TE = 4.8 ms; flip angle = 8°; 220 slices). A single resting-state BOLD run used single-shot GE-EPI (3 mm isotropic; TR = 2000 ms; TE = 25 ms; flip angle = 90°; 40 interleaved axial slices; 240 volumes; 8 min). Participants were also instructed to remain in a relaxed wakeful state while viewing a white fixation cross against a black background. Unlike the 7T cohort, continuous cardiac and respiratory waveforms were not acquired; instead, per-volume heart rate and peripheral oxygen saturation (SpO_2_) were recorded during scanning.

### fMRI preprocessing

Both cohorts were preprocessed using *fMRIPrep* 25.2.3 (Esteban et al., 2019), based on *Nipype* 1.10.0 (Gorgolewski et al., 2011), executed via Apptainer (v1.3.3) on the Spartan HPC cluster (University of Melbourne). Each subject’s T1-weighted image was corrected for intensity non-uniformity with N4BiasFieldCorrection (ANTs 2.6.2; Tustison et al., 2010), skull-stripped with *antsBrainExtraction* (OASIS30ANTs template), segmented into tissue classes with *fast* (FSL 6.0.7.12; Zhang et al., 2001), and nonlinearly normalized to MNI152NLin2009cAsym space via *antsRegistration* (Fonov et al., 2011).

For the single BOLD run per subject, a reference volume was generated, and motion parameters were estimated using *mcflirt* (Jenkinson et al., 2002). Slice-timing correction was omitted for the 7T multiband data (TR = 0.8 s; Glasser et al., 2013) but applied for the 3T data (TR = 2.0 s). The BOLD reference was co-registered to the T1w reference using boundary-based registration (Greve & Fischl, 2009). Confound time-series including framewise displacement (FD), DVARS, global signals, and anatomical CompCor components were computed. Volumes with FD > 0.5 mm or DVARS > 1.5 SD were flagged as motion outliers. Preprocessed BOLD images were resampled to a 2 mm MNI analysis grid via a single-step interpolation composing all pertinent transformations.

### Physiological noise modeling

In the 7T cohort, physiological noise regressors were generated using the PhysIO toolbox (Kasper et al., 2017) from the TAPAS software suite. Three sets of physiological regressors were generated: (1) RETROICOR (Glover & Ress, 2000; cardiac order 3, respiratory order 4, interaction order 1; 14 Fourier regressors); (2) heart-rate variability convolved with the cardiac response function (2 regressors); and (3) respiratory volume per time convolved with the respiratory response function (2 regressors), producing 18 physiological regressors per subject.

In the 3T cohort, continuous waveforms were unavailable. Two physiological regressors were constructed: (1) the per-volume heart rate time-series demeaned and convolved with the cardiac response function (Chang et al., 2009) peak-normalized and z-scored; and (2) the per-volume SpO_2_ time-series, z-scored. In both cohorts, anatomical CompCor denoising (see below) was additionally used to capture residual physiological variance, including signal fluctuations associated with nearby ventricular and white-matter compartments.

### Denoising

Denoising was performed with the CONN toolbox (release 22.v2407; Whitfield-Gabrieli & Nieto-Castanon, 2012), running on SPM12 (release 7771; Penny et al., 2007), with preprocessed BOLD images in MNI space at 2 mm resolution as input.

The following confound regression pipeline was applied to all analyses: scrubbing of motion outliers (FD > 0.5 mm or DVARS > 1.5 SD; Power et al., 2014), anatomical CompCor (5 white-matter + 5 CSF principal components; Behzadi et al., 2007), 12 realignment regressors (6 motion parameters + 6 first-order derivatives; Friston et al., 1996), physiological noise regressors (18 in the discovery cohort, 2 in the replication cohort; see above), session effects and their derivatives, and linear trends.

For the seed-based connectivity and moderation analyses, temporal bandpass filtering (0.008-0.09 Hz; Hallquist et al., 2013) was additionally applied. For the spDCM analysis, only a high-pass filter (0.008 Hz) was applied, as spDCM models the full cross-spectral density of the data (Razi et al., 2015).

### Region-of-interest definition

#### Habenula segmentation and ROI definition

Individual-specific habenula masks were generated in native space from each participant’s high-resolution anatomical image (0.75 mm isotropic) using the MAGeTbrain algorithm (Chakravarty et al., 2013; Pipitone et al., 2014) – a multi-atlas segmentation framework that propagates expert-delineated labels through a template library to the target brain via nonlinear registration (Figure S1). The pipeline used 5 labeled atlases and a 21-brain template library drawn from the study sample, with label fusion via majority vote. From each label map, separate *left*, *right*, and *bilateral* binary masks were extracted.

Functional-resolution ROIs were generated using an iterative volume optimization procedure adapted from Kung et al., 2025, applied separately to *left* and *right* habenula masks to preserve hemisphere-specific anatomical fidelity. Each hemispheric mask was projected to the 2 mm MNI functional grid using linear interpolation, CSF-overlapping voxels were excluded (probability > 0.2), and binarization thresholds were swept from 0.01 to 0.99 in increments of 0.01 to identify the first ROI whose volume fell within ±10% of the corresponding 1 mm anatomical reference. Because hemispheric habenula ROIs are small relative to the voxel grid, the tolerance was relaxed to *max (10% × reference volume, 8 mm³)* – i.e., at least one voxel volume was always permitted. Bilateral ROIs were constructed as the union of the optimized hemispheric ROIs. The same procedure was applied to the 3T cohort, except that the 1 mm MNI reference grid was sourced from TemplateFlow rather than *fMRIPrep* res-1 outputs. An overview of the full ROI preparation pipeline is shown in Figure S1. Validation of the masks was performed with seed-based connectivity analysis (see below).

#### Monoaminergic nuclei ROI definition

A priori regions of interest were selected from the Brainstem Navigator atlas (https://www.nitrc.org/projects/brainstemnavig/) to represent the core monoaminergic nuclei that receive habenular projections. The noradrenergic system was represented by the LC, the serotonergic system by the DR, and the dopaminergic system by the VTA and SN (Figure 1a). All probabilistic atlas masks were thresholded at 0.35 in MNI152NLin2009cAsym space at 1 mm resolution.

**Figure 1.**
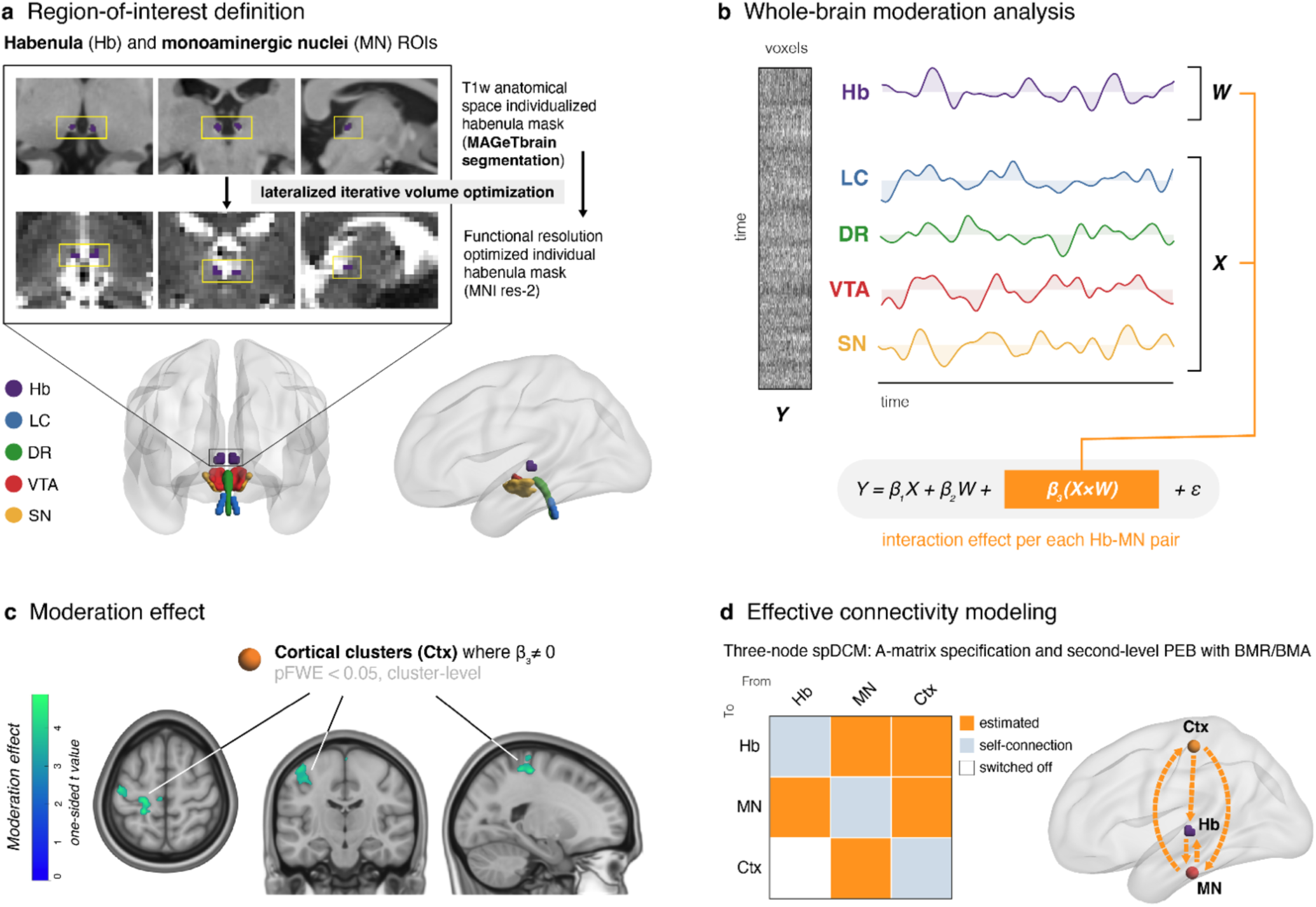
Analytical pipeline for the exploratory moderation analysis. A whole-brain moderation analysis identified cortical regions where habenula activity conditioned the coupling between a monoaminergic nucleus and cortex; the resulting clusters then defined the cortical node of a three-node circuit whose effective connectivity was modeled with spectral dynamic causal modeling (spDCM). **a**, Region-of-interest definition. Monoaminergic nuclei – locus coeruleus (LC), dorsal raphe (DR), ventral tegmental area (VTA) and substantia nigra (SN) – were derived from the Brainstem Navigator probabilistic atlas, thresholded at probability ≥ 0.35. Individual habenula (Hb) masks were segmented on each participant’s native T1-weighted image using MAGeTbrain and transformed to the 2 mm MNI functional grid through an iterative volume-optimization procedure applied separately to the left and right habenula. Insets show one representative participant in anatomical space (upper) and at functional resolution (lower). **b**, Whole-brain moderation analysis. Denoised BOLD time-series were extracted from each region of interest; the habenula served as the moderator (*W*) and each monoaminergic nucleus in turn as the predictor (*X*), with whole-brain voxelwise BOLD as the outcome (*Y*, shown as a carpet plot). For each moderator–predictor pair, a voxelwise general linear model tested whether habenula activity moderated the coupling between the monoaminergic nucleus and each brain voxel, *Y* = β₁*X* + β₂*W* + β₃(*X* × *W*) + ε. The interaction term β₃ is the effect of interest. **c**, Moderation effect. Clusters where β₃ differed significantly from zero, surviving cluster-level FWE correction at p ≤ 0.05. Each surviving cluster defined a cortical node (Ctx) for effective connectivity modeling, as a 4 mm radius sphere centered on the cluster peak. Color bar indicates *t* values of the interaction. **d**, Effective connectivity modeling. Each Ctx–Hb–MN triad was modeled with spDCM. The A-matrix comprised five directed connections and three self-connections; the habenula-to-cortex connection was switched off before inversion on anatomical grounds. Group-level parameters were estimated under a Parametric Empirical Bayes (PEB) scheme with mean-centered sex as a second-level covariate, followed by Bayesian Model Reduction and Averaging (BMR and BMA, respectively). Brain renderings were generated in BrainNet Viewer on the ICBM152 template surface. *Hb*, habenula; *MN*, monoaminergic nucleus; *Ctx*, cortical cluster; *LC*, locus coeruleus; *DR*, dorsal raphe; *VTA*, ventral tegmental area; *SN*, substantia nigra.

#### Seed-based connectivity

Whole-brain habenula seed-based connectivity was computed in the discovery using the CONN toolbox (release 22.v2407), to place the ACC node from our own data rather than from an external coordinate, to test whether connectivity patterns reported in previous standard- and ultra-high-field studies were reproduced (Ely et al., 2019; Torrisi et al., 2017), and to confirm habenula coupling with the monoaminergic nuclei. Data were smoothed with a 2 mm FWHM Gaussian kernel, and group-level analyses were run for the whole sample and to test for differences between left and right habenula seeds and between sexes, using non-parametric threshold-free cluster enhancement (TFCE) with FWE correction at p < 0.05 (10,000 permutations). Seed-based connectivity of the ACC node was computed in the same way for the whole sample.

#### ACC ROI definition

The ACC was selected a priori as the cortical node of the hypothesis-driven circuits, and its position was taken from the strongest cortical cluster in the whole-brain seed-based connectivity map of the habenula in the discovery cohort (Figure S2a). A 4 mm radius sphere centered on the peak of the cluster (MNI +2, +36, +8) formed the ACC node. This location corresponds to the pregenual ACC and lies within the default mode network of the Yeo 7-network parcellation (Yeo et al., 2011).

### Exploratory moderation analysis

As an exploratory approach to identify cortical regions whose coupling with monoaminergic nuclei depended on habenula activity, we used whole-brain voxelwise moderation as a region-agnostic localizer (Figure 1b–c). A moderation model asks whether the association between two signals varies as a function of a third, without specifying where in cortex the dependency should be found or with which monoaminergic nucleus.

In the discovery cohort, habenula activity time-series entered as the moderator (*W*) and a monoaminergic nucleus time-series as the predictor (*X*), with voxelwise BOLD activity as the outcome (*Y*). Habenula and monoaminergic nuclei time-series were extracted from unsmoothed, denoised data on import into CONN, to avoid increasing partial-volume effects in these small ROIs. The outcome images were smoothed with a 6 mm FWHM Gaussian kernel, to increase signal-to-noise and meet the smoothness assumptions of parametric cluster-level inference. The GLM for each voxel was (Figure 1b):

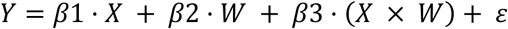

The interaction term β_3_ was the coefficient of interest, as it operationalized our aim to identify regions where habenula activity moderated the coupling between monoaminergic and cortical activity (Figure 1c).

Each cluster surviving family-wise error (FWE) threshold correction yielded a three-node circuit involving the habenula, a monoaminergic nucleus and a cortical region, which was carried forward to effective connectivity modeling.

#### First-level moderation

For each subject and each moderator-by-predictor combination, the model was estimated in SPM12 with an explicit subject-specific mask. The predictor (i.e., the monoaminergic nucleus ROI time-series) and moderator (i.e., the individual habenula ROI time-series) were z-scored before forming the interaction product, which placed both time-series on a common scale and reduced collinearity between the interaction term and the main-effect regressors. A T-contrast for this interaction yielded participant-level maps of habenula moderation strength.

#### Second-level moderation

Subject-level interaction maps were submitted to a group-level model per moderator-by-predictor combination, consisting of a one-sample t-test with contrasts for positive (β_3_ > 0) and negative (β_3_ < 0) moderation effects.

Cortical clusters were anatomically labeled with the Neuromorphometrics atlas, each cluster taking the label of the parcel containing the largest proportion of its voxels. Implicit masking was enabled with no global normalization. Statistical inference used cluster-level FWE correction at p ≤ 0.05, with a voxelwise cluster-forming threshold of p < 0.001 (uncorrected). The group-peak coordinate of the cortical cluster set the location of a 4 mm sphere that was used as cortical node for the effective connectivity modeling of the exploratory circuits.

### Spectral dynamic causal modeling

Effective connectivity was estimated using spDCM on the two sets of circuits: the ACC circuits and the exploratory circuits derived from the moderation analysis (Figure 1d).

Unlike functional connectivity, which quantifies undirected statistical dependencies between time-series (e.g., zero-lag correlations), dynamic causal modeling (DCM) estimates effective connectivity – the directed influence that one region exerts over another (Friston et al., 2014; Novelli et al., 2024). Within a Bayesian framework, DCM fits a biophysically informed generative model of the neuronal dynamics underlying the BOLD signal, inferring the hidden neuronal interactions most likely to have produced the observed data. Each estimated connection has a sign and a magnitude indicating whether one region’s activity excites (positive) or inhibits (negative) another, and in which direction, expressed as a rate of change (in Hz). spDCM is the variant suited for resting-state data: rather than modeling the time-series directly, it fits the cross-spectral density – the frequency-domain equivalent of the cross-covariance between regions – under the assumption that the statistics of endogenous neuronal fluctuations are stationary over the scan, making it appropriate for data acquired without experimental inputs (Friston et al., 2014; Novelli et al., 2024; Razi et al., 2015).

#### Node definition

Each spDCM model comprised three nodes: the habenula, a monoaminergic nucleus and a cortical region (i.e., the ACC or another cortical region identified in the exploratory moderation analysis). The time-series of each node was extracted from unsmoothed, denoised data as its first eigenvariate, as computed by *spm_regions* (Zeidman et al., 2019).

#### Model specification

All spDCM analyses were performed in SPM12 (release 7771). Models were specified with all directed connections between nodes and all self-connections, with the exception of the connection from the habenula to the cortical node, which was switched off before inversion on anatomical grounds (Figure 1d). Direct habenulo-cortical projections are not described in the mammalian brain: cortical afferents reach the habenula through the stria medullaris, whereas habenular efferents leave through the fasciculus retroflexus to the monoaminergic nuclei and other brainstem targets (Groos & Helmchen, 2024; Herkenham & Nauta, 1979; Hikosaka et al., 2008; Roman et al., 2020; Sutherland, 1982).

As a sensitivity analysis, all circuits were also estimated with the habenula-to-cortex connection included in an alternative fully connected model (see Results).

Cross-spectral density was fitted over 1/128 to 0.10 Hz across 32 frequency bins (Razi et al., 2015). Individual models were estimated using variational Laplace. Model fit was assessed with four diagnostics: variance explained, cross-subject mismatch, largest connection strength and posterior correlation (Figure S3). In particular, variance explained was computed per node as well as globally, since a global figure can be carried by one region when others are poorly fitted.

#### Group-level inference

Group-level effective connectivity was estimated using Parametric Empirical Bayes (PEB), a hierarchical Bayesian framework that takes each subject’s full posterior connectivity estimates – both parameter values and their uncertainty – to the second level, where individual variability is modeled as random effects around a group mean (Friston et al., 2016; Zeidman et al., 2019). Each PEB model included an intercept and mean-centered sex as a second-level covariate of interest, coded such that a positive sex effect indicates a more positive estimate in males. Bayesian Model Reduction (BMR) and Bayesian Model Averaging (BMA) were then applied via *spm_dcm_peb_bmc* to prune connections without evidence and average over the remaining model space, retaining connections with strong evidence (posterior probability [Pp] > 0.95).

Effect sizes are reported as posterior expectations (Ep) with 95% credible intervals derived from the PEB model before BMR. Self-connections are estimated as unitless log-scaling parameters θ and are constrained to be inhibitory; they are reported as the corresponding rate, −0.5·exp(θ) Hz, where the prior value of −0.5 Hz corresponds to θ = 0. Only their magnitude is estimated, since the sign follows from the parameterization. In the covariate block, a sex effect on a self-connection is a difference between two log-scaling parameters and is not itself a rate; it is therefore reported as the difference between the two sex-specific rates, (−0.5·exp(θ_male)) − (−0.5·exp(θ_female)) Hz, where θ_male = θ_mean + 0.5·θ_sex and θ_female = θ_mean − 0.5·θ_sex under mean-centered sex coding.

#### 5-fold cross-validation

Five-fold cross-validation was applied to assess the stability of group-level estimates. Participants were partitioned into five sex-balanced folds of ten participants, with the covariate re-centered within each training set. PEB, BMR and BMA were re-estimated on four-fifths of participants per fold. For each connection, inclusion frequency – the proportion of folds achieving Pp > 0.95 – and the mean and standard deviation of Ep across folds were computed.

#### Comparison of serial motifs

To test whether the habenula relays cortical influence on monoaminergic nuclei (see Introduction), we compared all two-connection serial motifs that can be constructed within the specified model (node mapping: 1 = habenula, *Hb*; 2 = monoaminergic nucleus, *MN*; 3 = cortical region, *Ctx*). Of the six serial chains that can be formed over three nodes, two require the habenula-to-cortex connection and were excluded on the anatomical grounds described above. Four serial motifs remain: the top-down habenula relay (Ctx→Hb→MN), the top-down monoaminergic relay (Ctx→MN→Hb), the bottom-up monoaminergic relay (Hb→MN→Ctx), and the cortical relay (MN→Ctx→Hb).

Each motif was compared on free energy against the BMA-implied model – the model retaining only those connections surviving BMR at Pp > 0.95, which is the model whose parameters are reported throughout the manuscript. A separate PEB model was inverted *de novo* for each motif and for the BMA-implied reference, so that the precision hyperparameters were re-estimated under each model’s own priors. We acknowledge that the BMA-implied model is expected to be favored over any of these restrictions on model evidence. The comparison is nonetheless reported because the serial motifs address a specific hypothesis and are assessed on their own terms.

#### Replication

The circuits defined in the discovery cohort were tested in the replication cohort using cortical nodes centered on the same peak coordinates. Applying the same pipeline (including 5-fold cross-validation), we assessed whether their effective connectivity patterns were supported in this independent replication cohort. Because estimates were systematically smaller at 3T (Figure 2e), circuits were compared across cohorts on sign, retention and the relative strengths of connections.

**Figure 2.**
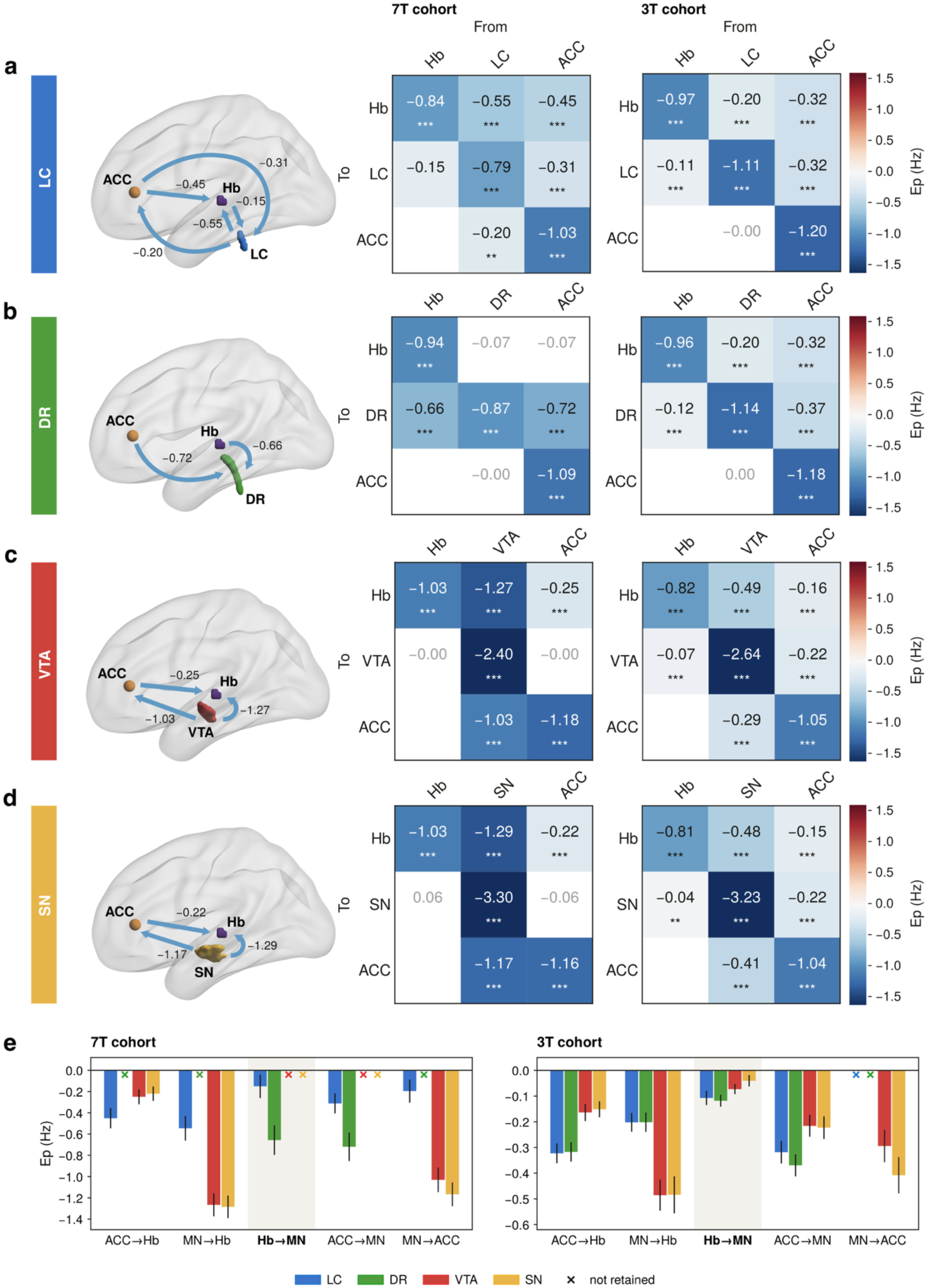
Effective connectivity in the a priori ACC–habenula–monoaminergic circuits at rest. Four three-node spectral DCMs were estimated, each comprising the anterior cingulate cortex (ACC), the habenula (Hb) and one monoaminergic nucleus: the locus coeruleus (**a**), the dorsal raphe (**b**), the ventral tegmental area (**c**) and the substantia nigra (**d**). The ACC and habenula nodes were identical across the four models, so differences between them are attributable to the monoaminergic node. Each was estimated independently in the 7T discovery cohort and the 3T replication cohort (n = 50 each). Left, node placement and the retained connections, with arrow labels giving the 7T posterior expectation. Brain renderings were generated in BrainNet Viewer on the ICBM152 template surface. Right, group-level parameter estimate matrices from Parametric Empirical Bayes with mean-centered sex as a second-level covariate, showing the commonalities (group-mean) effect; rows are targets and columns are sources, so cell (*i*, *j*) is the influence of region *j* on region *i*. All values are in Hz. Colored cells are parameters retained after Bayesian model reduction and averaging at posterior probability Pp > 0.95; parameters not retained are shown with their estimate number in gray. Asterisks give five-fold cross-validation inclusion frequency: * 3/5 folds, ** 4/5, *** 5/5; retained parameters without asterisks were retained in fewer than 3/5 folds. The habenula-to-cortex connection was switched off before model inversion on anatomical grounds and does not appear. **e**, Posterior expectations of the five estimable connections in each circuit, grouped by connection and colored by monoaminergic system; whiskers are 95% credible intervals. Parameters not retained are marked with a cross at zero. The habenula-to-nucleus connection is shaded. Note that the two cohorts are plotted on different y-axes. Hb, habenula; ACC, anterior cingulate cortex; LC, locus coeruleus; DR, dorsal raphe; VTA, ventral tegmental area; SN, substantia nigra; MN, monoaminergic nucleus.

### Software and computing environment

Key software included *fMRIPrep* 25.2.3, ANTs 2.6.2, FSL 6.0.7.12, MINC Toolkit 1.9.18.2, CONN 22.v2407, SPM12 (release 7771), PhysIO (TAPAS), TemplateFlow 25.0.4, and the Brainstem Navigator atlas. All analyses were conducted on the Spartan HPC cluster (University of Melbourne) using SLURM job scheduling.

## Results

### ACC-habenula-monoaminergic circuit architecture

The ACC node was centered on the peak of the strongest cortical cluster of the habenula seed-based connectivity map in the discovery cohort. Both seed-based connectivity maps of the habenula and the ACC included all four monoaminergic nuclei, the LC and DR to a lesser extent than the VTA and SN (Figure S2d–i).

To test whether circuit organization differed across monoaminergic systems, we estimated effective connectivity with spDCM in the four a priori ACC circuits, which differed only in their monoaminergic node. The models fitted the observed cross-spectra well, with median global variance explained of 88.0–89.9% across circuits in the discovery cohort and 92.3–92.9% in the replication cohort, and no fit or participant was excluded (Figure S3). After second-level PEB with BMR and BMA, every retained connection (i.e., with posterior probability Pp > 0.95) was inhibitory (Figure 2).

#### Locus coeruleus

The ACC-habenula-LC circuit was the only ACC circuit in which all five directed connections were retained in the discovery cohort (Figure 2a). Habenula-to-LC was the weakest (*posterior expectation*, Ep = −0.151 Hz) and least stable under cross-validation, recovered in 2/5 folds, while every other connection was recovered in at least 4/5 (Table S1: *ACC-Hb-LC*).

#### Dorsal raphe

The ACC-habenula-DR circuit was the sparsest in the discovery cohort, retaining only the two connections that terminate on the DR, from the habenula and from the ACC (Figure 2b). Habenula-to-DR was the strongest habenula efferent among the ACC circuits (Ep = −0.657 Hz). Both retained connections were recovered in 5/5 cross-validation folds (Table S1: *ACC-Hb-DR*).

#### Ventral tegmental area and substantia nigra

The VTA and SN circuits retained the same connections (Figure 2c, d). In the discovery cohort, each retained the connections from the VTA or SN to the habenula and the ACC, and from the ACC to the habenula, with nearly identical inhibitory magnitudes. These connections were robust, recovered in 5/5 folds (Table S1: *ACC-Hb-VTA, ACC-Hb-SN*).

#### Replication

The relative strengths of connections across monoaminergic nuclei were consistent across cohorts (Figure 2e). In the discovery and replication cohorts, habenular and cortical influences on the monoaminergic nucleus were strongest for the DR, followed by the LC, and weakest for the VTA and SN, whereas the VTA and SN exerted a stronger influence than the LC and the DR on both the habenula and the ACC. The VTA and SN profiles remained closely matched. However, the replication cohort was less sensitive to pruning, retaining four of five directed connections in the LC and DR circuits and all five in the VTA and SN circuits, so the discovery-cohort retention pattern did not replicate (Table S1, *3T*).

### Exploratory whole-brain analysis

#### Moderation analysis

The whole-brain exploratory moderation analysis identified two sensorimotor regions whose coupling with the LC increased with habenula activity: the left precentral gyrus (lPreCG) and the left postcentral gyrus (lPoG; Table 2; Figure 3). No cortical region emerged for the DR, VTA or SN. Each cluster defined the cortical node of a circuit carried forward to effective connectivity modeling.

**Table 2.** Cortical clusters where habenula activity moderated locus coeruleus–cortical coupling in the 7T discovery cohort (n = 50).

| **W** | **X** | **Y** | **Interaction (β<sub>3</sub>)** | **x** | **y** | **z** | **k** | **T** | **pFWE** |
|---|---|---|---|---|---|---|---|---|---|
| **Hb** | **LC** | **Left PreCG** | > 0 | −22 | −26 | +56 | 245 | 4.50 | 0.004 |
| **Hb** | **LC** | **Left PoG** | > 0 | −48 | −14 | +56 | 150 | 4.34 | 0.032 |

Peak coordinates are in MNI space. *W*, moderator; *X*, predictor; *Y*, outcome, labeled with the Neuromorphometrics atlas. *k*, cluster extent in voxels; *pFWE*, cluster-level family-wise error-corrected p value (cluster-forming threshold p < 0.001, uncorrected). *Hb*, habenula; *LC*, locus coeruleus; *PreCG*, precentral gyrus; *PoG*, postcentral gyrus.

**Figure 3.**
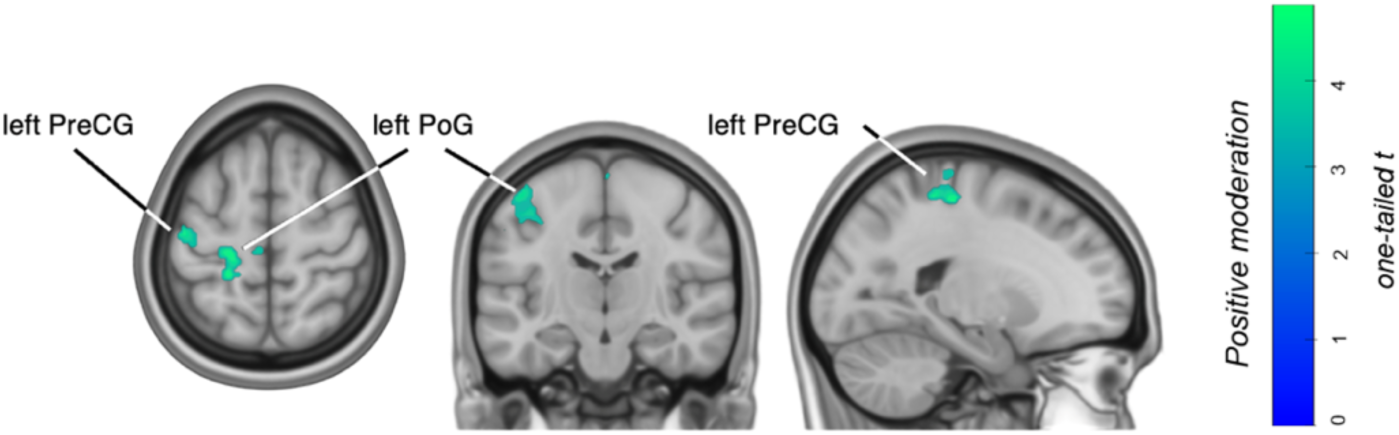
Habenula moderation of locus coeruleus–cortical coupling. Cortical clusters where habenula BOLD signal positively moderated coupling between the locus coeruleus and a cortical region in the 7T discovery cohort (n = 50). Habenula activity moderated LC coupling with the left precentral gyrus (pFWE= 0.004) and the left postcentral gyrus (pFWE = 0.032). Maps are thresholded at p < 0.001 (voxel-level, uncorrected) for display; only clusters surviving cluster-level FWE correction (p ≤ 0.05) are reported. Color bar indicates one-tailed *t* values for positive moderation; no clusters survived for negative moderation. *Hb*, habenula; *LC*, locus coeruleus; *PreCG*, precentral gyrus; *PoG*, postcentral gyrus.

#### spDCM analyses informed by exploratory cortical nodes

In the discovery cohort, both exploratory circuits showed a densely connected and inhibitory architecture (Figure 4). The lPreCG circuit retained all connections except the LC-to-lPreCG (Figure 4a), whereas the lPoG circuit retained all five connections (Figure 4b). As in the ACC-habenula-LC circuit, habenula-to-LC was the weakest and least stable connection, recovered in 2/5 folds in both circuits, while every other retained connection was recovered in 5/5 folds. In the replication cohort, the four connections retained in both discovery circuits replicated with the same sign. LC-to-cortex was the exception, showing the opposite retention pattern on replication, retained in the lPreCG circuit and pruned in the lPoG circuit (Figure 4, *3T cohort*; Table S1).

**Figure 4.**
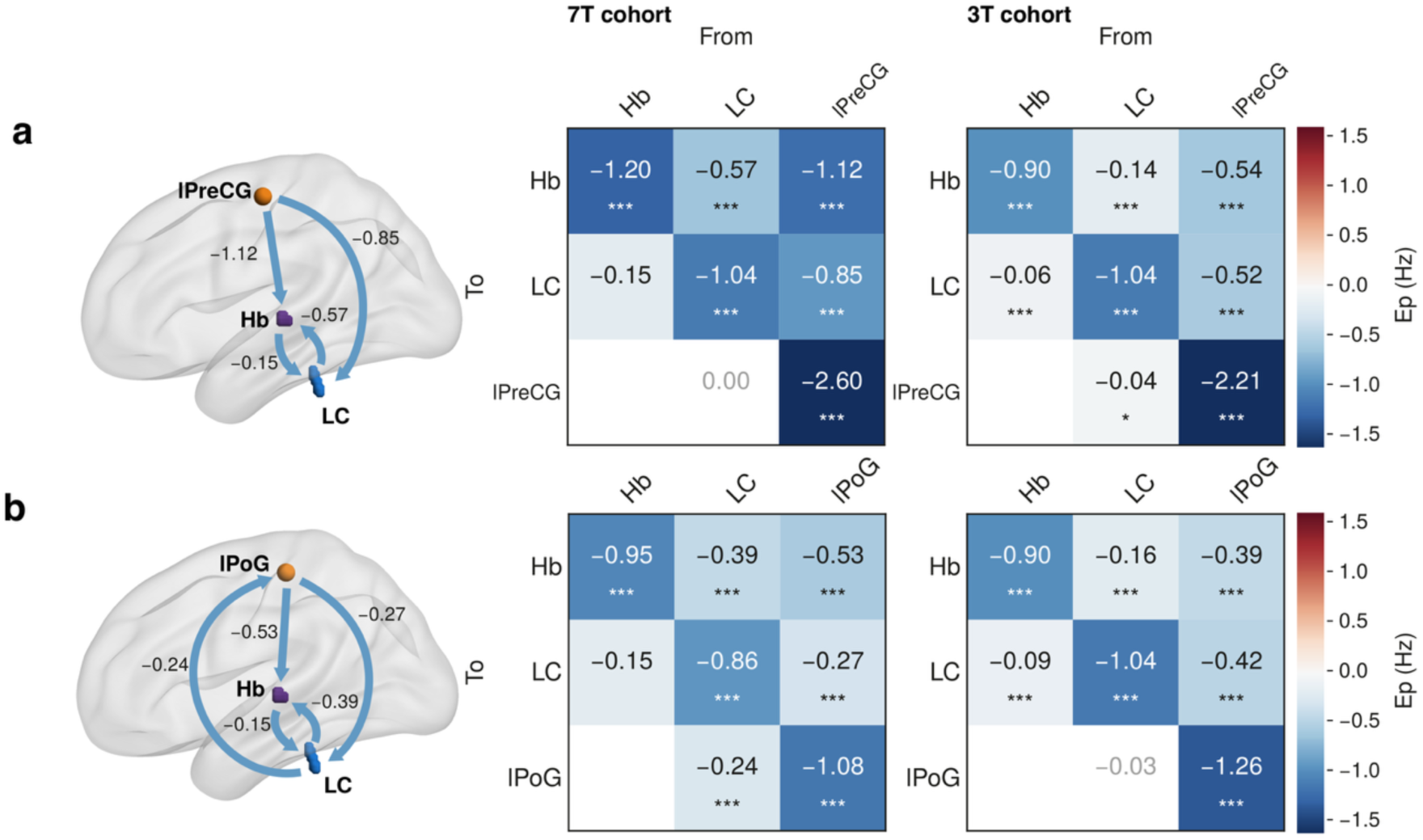
Effective connectivity in the habenula–locus coeruleus–cortical circuits derived from the exploratory moderation analysis. Two three-node spectral DCMs were estimated, comprising the habenula, the locus coeruleus and one of the two cortical peaks identified by the moderation analysis: the left precentral gyrus (a) and the left postcentral gyrus (b). Each was estimated independently in the 7T discovery cohort and the 3T replication cohort (n = 50 each). Left, node placement and the retained connections, with arrow labels giving the 7T posterior expectation. Brain renderings were generated in BrainNet Viewer on the ICBM152 template surface. Right, group-level parameter estimate matrices from Parametric Empirical Bayes with mean-centered sex as a second-level covariate, showing the commonalities (group-mean) effect; rows are targets and columns are sources, so cell (*i*, *j*) is the influence of region *j* on region *i*. All values are in Hz. Colored cells are parameters retained after Bayesian model reduction and averaging at posterior probability Pp > 0.95; parameters not retained are shown with their estimate number in gray. Asterisks give five-fold cross-validation inclusion frequency: * 3/5 folds, ** 4/5, *** 5/5; retained parameters without asterisks were retained in fewer than 3/5 folds. The habenula-to-cortex connection was switched off before model inversion on anatomical grounds and does not appear. *Hb*, habenula; *LC*, locus coeruleus; *lPreCG*, left precentral gyrus; *lPoG*, left postcentral gyrus.

### Comparison of serial motifs

In a restricted model comparison space, four serial motifs were compared in every circuit to test whether the habenula relays cortical influence to monoaminergic nuclei. Contrary to our hypothesis, the top-down habenula relay (Ctx→Hb→MN) was not favored in any circuit in either cohort. In the four ACC circuits, the top-down monoaminergic relay (Ctx→MN→Hb) was favored in the discovery cohort and replicated in the 3T cohort. Of the two exploratory circuits, the lPreCG circuit favored the same motif in the discovery and replication cohorts, while the lPoG circuit favored the cortical relay (MN→Ctx→Hb) in the discovery cohort and the top-down monoaminergic relay on replication (Figure 5).

**Figure 5.**
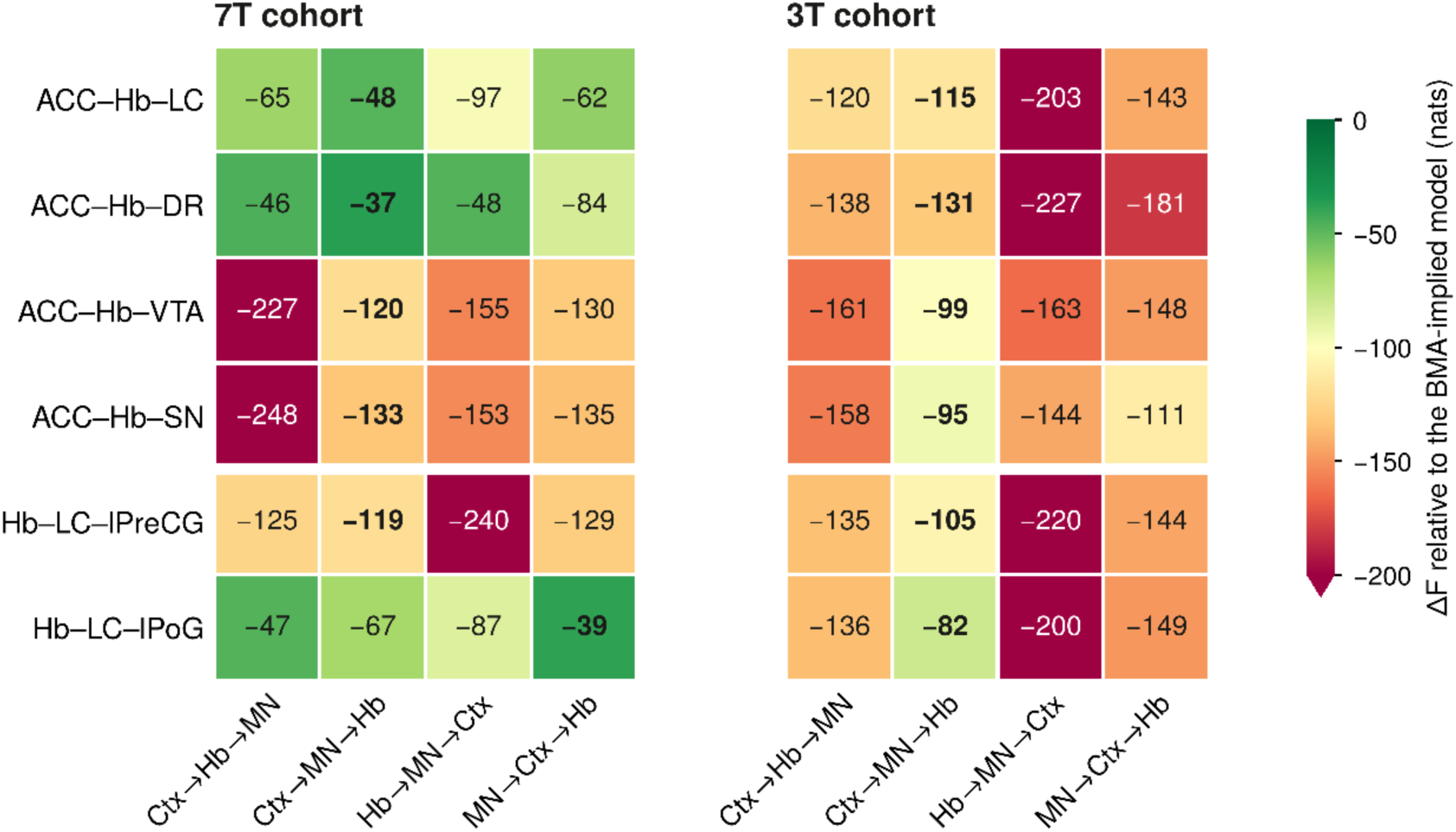
Comparison of serial motifs within each circuit. Free-energy difference between each of the four serial motifs and the BMA-implied model (the model retaining only the connections that survived Bayesian model reduction and averaging at Pp > 0.95), in nats, for each circuit in the 7T discovery and 3T replication cohorts. All values are negative, so no motif afforded evidence gains over the BMA-implied model in any circuit or cohort; the most favored motif in each circuit, the one with the smallest deficit, is shown in bold. Motifs: the top-down habenula relay (Ctx→Hb→MN), the top-down monoaminergic relay (Ctx→MN→Hb), the bottom-up monoaminergic relay (Hb→MN→Ctx) and the cortical relay (MN→Ctx→Hb). Hb, habenula; MN, monoaminergic nucleus; Ctx, cortical region; BMA, Bayesian model averaging.

None of the motifs outperformed the reduced models obtained after BMR and BMA, so this comparison indicates only which motif was best supported relative to the others.

### Sex effects in effective connectivity circuits

Sex was included as a covariate of interest in all circuits to assess differences in effective connectivity between women and men. In the discovery cohort, sex effects were limited and predominantly observed in the three circuits involving the LC (Figure 6). Across these circuits, habenula-to-LC was more inhibitory in males, whereas LC-to-habenula connectivity was more inhibitory in females. The latter was the most consistent effect, retained across all cross-validation folds in all three circuits. Cortical-LC connections showed similar directional asymmetry in the ACC and lPreCG circuits (Figure 6a, b), with stronger cortex-to-LC inhibition in males and stronger LC-to-cortex inhibition in females. Habenula self-inhibition was weaker in males in the ACC-Hb-LC and lPoG circuits, and the lPoG circuit also showed sex effects on cortical self-inhibition and cortex-to-habenula connectivity. Although robust in the discovery cohort, none of these effects replicated (Figure 6, Table S2). In the remaining ACC circuits, sex effects were restricted to habenula self-inhibition in the DR circuit and SN-to-ACC connectivity in the SN circuit (Table S2).

**Figure 6.**
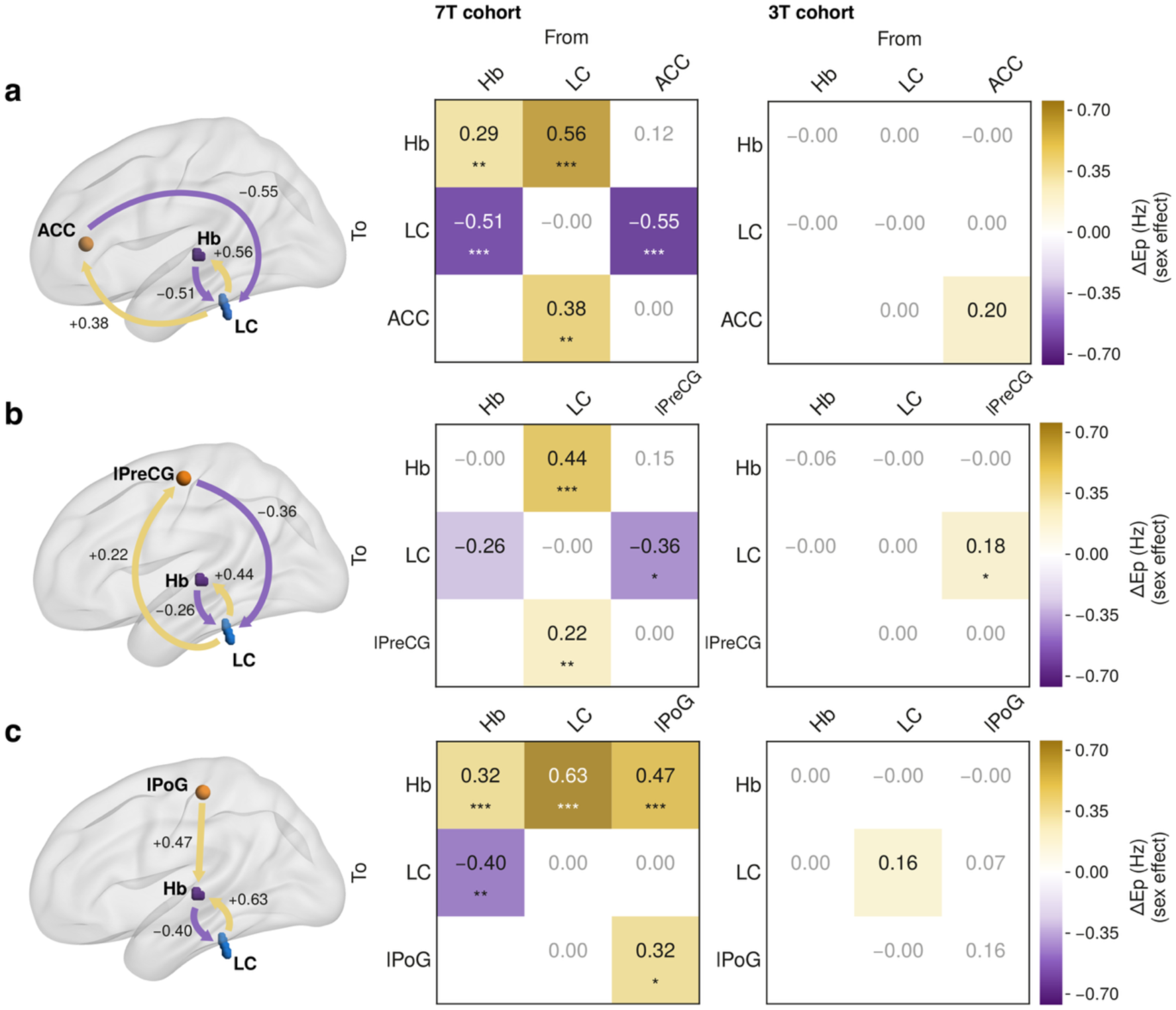
Sex differences in effective connectivity in the habenula–locus coeruleus circuits. Sex effects from the covariate block of the Parametric Empirical Bayes models of the three circuits comprising the habenula and the locus coeruleus: the a priori ACC–Hb–LC circuit (**a**; group mean in Figure 2a) and the exploratory circuits with the left precentral gyrus (**b**) and the left postcentral gyrus (**c**; group mean in Figure 4). Sex was mean-centered and coded as male minus female, so a positive value indicates a more positive estimate in males; on the diagonal, a positive value indicates weaker self-inhibition in males. Each circuit was estimated independently in the 7T discovery cohort and the 3T replication cohort (n = 50 each, 25 per sex). Left, node placement and the retained sex effects, with arrow labels giving the 7T estimate and arrow color following the color scale. Brain renderings were generated in BrainNet Viewer on the ICBM152 template surface. Right, parameter estimate matrices for both cohorts; rows are targets and columns are sources, so cell (*i*, *j*) is the influence of region *j* on region *i*. All values are in Hz. Colored cells are parameters retained at posterior probability Pp > 0.95; parameters not retained are shown with their estimate number in gray. Asterisks give five-fold cross-validation inclusion frequency: * 3/5 folds, ** 4/5, *** 5/5; retained parameters without asterisks were retained in fewer than 3/5 folds. The habenula-to-cortex connection was switched off before model inversion on anatomical grounds and does not appear. Sex effects in all circuits are listed in Table S2. *Hb*, habenula; *ACC*, anterior cingulate cortex; *LC*, locus coeruleus; *lPreCG*, left precentral gyrus; *lPoG*, left postcentral gyrus.

Removing sex as a covariate from the second-level PEB model left connection retention unchanged in both cohorts, with one exception: the habenula-to-LC connection in the ACC-habenula-LC circuit of the discovery cohort, whose posterior probability fell marginally below the threshold (from 0.965 to 0.949).

### Dependence on model design

To check whether results depended on model design, we additionally tested a fully connected model. Model evidence favored including the habenula-to-cortex connection in all six circuits in the discovery cohort (Table S3). In this fully connected model, habenular influence on the monoaminergic nuclei remained weak, with the DR again the exception. In the ACC circuits, the VTA and SN remained the strongest senders to the habenula and ACC and the DR and LC the strongest recipients of ACC input, an ordering that replicated (Figure S4; Table S3). In the discovery cohort, habenula-to-VTA and habenula-to-SN were retained as weak positive connections, which did not replicate. Sex effects were again concentrated in the habenula–LC circuits (Table S4).

## Discussion

Using spDCM of resting-state fMRI from two independent cohorts, we investigated whether cortico-habenular-monoaminergic circuits exhibit a common organization across monoaminergic systems, and whether the habenula relays cortical influence to monoaminergic nuclei at rest. In circuits involving the habenula, monoaminergic nuclei, and either the ACC or sensorimotor cortex, all connections supported by strong evidence were inhibitory. Consistent across cohorts, the relative strengths of these connections varied across monoaminergic systems and habenular influence on most monoaminergic nuclei was weak. A comparison of alternative pathways within each circuit did not consistently support our hypothesis of the habenula as a relay of cortical influence. Sex-related effects were predominantly observed in circuits involving the LC but did not replicate across cohorts.

### ACC-habenula-monoaminergic architecture differs across monoaminergic systems

We examined circuits linking the ACC and habenula to each of four monoaminergic nuclei: the LC, DR, VTA and SN. All three nodes within each circuit showed functional coupling in the seed-based connectivity maps (Figure S2), with the ACC emerging as the cortical cluster most strongly coupled with the habenula, consistent with previous resting-state findings (Ely et al., 2019; Torrisi et al., 2017). Because the ACC and habenula nodes were identical across circuits, differences in effective connectivity could be attributed to the monoaminergic nucleus. Consistently across cohorts, the VTA and SN exerted the strongest influence on the habenula and ACC, whereas the LC and DR received the strongest influences from these regions (Figure 2e), in line with previous observations of the habenula’s baseline connections in a reversal-learning paradigm (Hudson et al., 2026). This is also consistent with animal studies showing distinct communication pathways between the habenula and different monoaminergic systems, including direct projections to the LC and DR but predominantly indirect projections to dopaminergic neurons via the GABAergic rostromedial tegmental nucleus (Balcita-Pedicino et al., 2011; Groos & Helmchen, 2024; Herkenham & Nauta, 1979; Hu et al., 2020).

In the discovery cohort, the pattern of retained connections also differed across monoaminergic systems, although these differences did not fully replicate. The noradrenergic LC circuit showed the densest connectivity, retaining all five directed connections. Such extensive reciprocal interactions are consistent with findings in mice showing that lateral habenula neurons project monosynaptically to noradrenergic LC neurons (P. Sun et al., 2020), while noradrenaline released in the habenula enhances habenular firing through local astrocytes (Xin et al., 2025). By contrast, the serotonergic DR circuit showed the sparsest connectivity, retaining only the projections from the habenula and ACC to the DR. Anatomically, the DR receives substantial habenular projections, primarily from the medial portion of the lateral habenula (Herkenham & Nauta, 1979), which also receives prefrontal inputs (Kim & Lee, 2012; Mizumori & Baker, 2017), making convergent prefrontal and habenular influences on the DR plausible. The dopaminergic VTA and SN circuits exhibited identical connectivity patterns in the discovery cohort and remained closely matched in the replication cohort, potentially reflecting their shared anatomical connections with the habenula (Bell et al., 2023; Hu et al., 2020) and their anatomical proximity relative to the spatial resolution of fMRI.

The inhibitory ACC-to-habenula connection, retained in the noradrenergic and dopaminergic circuits, is consistent with a previous report of inhibitory effective connectivity in healthy individuals that shifts toward excitatory connectivity in treatment-resistant depression (Amiri et al., 2023). A similar shift has been observed in a perceptual decision task, in which dorsal ACC-to-habenula influence became excitatory under negative feedback (Hudson et al., 2026). Together with evidence implicating prefrontal-habenular pathways in depressive-like behavior in mice (Journée et al., 2026) and in the effects of ketamine (Dai et al., 2025), and given that habenular influence differed across monoaminergic systems, interventions acting at the prefrontal-habenular interface may have different downstream effects on each monoaminergic nucleus.

### Effective connectivity in sensorimotor–habenula–LC circuits

Our exploratory moderation analysis sought to identify brain regions whose functional coupling with monoaminergic nuclei varied as a function of habenula activity. The LC was the only monoaminergic nucleus for which such regions were identified. Higher habenula activity was associated with stronger LC coupling with the left precentral and postcentral gyri (Figure 3). These sensorimotor regions belong to task-positive networks toward which habenula resting-state connectivity is preferentially biased in healthy individuals (Ely et al., 2019).

The two resulting circuits reproduced the dense, inhibitory effective connectivity pattern observed in the ACC-habenula-LC circuit (Figure 4), suggesting that this organization may be characteristic of habenula-LC interactions rather than dependent on the specific cortical region involved. Notably, differences in resting-state functional connectivity between the habenula and the precentral and postcentral gyri have been reported in patients with mood disorders relative to controls, albeit in inconsistent directions (Fortin et al., 2025). Habenula-LC functional connectivity has also been reported to be elevated in inpatients with depression who did not respond to treatment (Gosnell et al., 2019) and associated with symptomatic improvement following ketamine treatment (Chen et al., 2024). Although previously reported as separate findings, these observations may reflect alterations within a common circuit in which habenula activity modulates functional coupling between the LC and sensorimotor regions, and could therefore be studied jointly as a single circuit in future work.

### Habenular influence on most monoaminergic nuclei is weak at rest

In the discovery cohort, the habenula-to-monoaminergic nucleus connection was pruned in the VTA and SN circuits, while in the three LC circuits it was the weakest connection and was retained in only 2/5 folds. Only the DR showed a robust influence from the habenula, which was also the strongest habenular efferent across circuits. Rodent studies indicate that each monoaminergic nucleus receive both direct excitatory and indirect inhibitory inputs from the habenula (Dodis et al., 2025). This balance might shift with behavioral context, as Hudson et al. (2026) showed that, relative to smaller baseline influences, habenular influence on the VTA and DR became inhibitory or excitatory under negative or positive feedback, respectively. At rest, these opposing influences may partially cancel each other out, resulting in the weak and unstable net effects observed here.

The comparison of serial motifs provided complementary evidence. Contrary to our hypothesis, the habenula was not favored as a top-down relay of cortical influence in any circuit; instead, the top-down monoaminergic and cortical relays were favored (Figure 5). This hypothesis was grounded in anatomical evidence (Roman et al., 2020) and functional models derived from studies of behaving animals (Hu et al., 2020; Mizumori & Baker, 2017) and task-based fMRI in humans (Hudson et al., 2026; Surroca-López et al., 2026), in which the habenula is described as a multifunctional integrative node that enables adaptive responses to changing environments. Our findings suggest that its regulatory influence on monoaminergic output may therefore be mainly recruited by behavioral demands, which are absent at rest, rather than exerted tonically.

Across the three LC circuits in the discovery cohort, the habenula-to-LC connection was more inhibitory in males, whereas the LC-to-habenula connection was more inhibitory in females (Figure 6). These observations are consistent with greater habenular projections to the LC in male mice (P. Sun et al., 2020), but should be considered preliminary as they did not replicate.

### Limitations

Several limitations should be acknowledged. Because effective connectivity derived from BOLD signal reflects systems-level influences, the uniformly inhibitory connections observed here cannot be attributed to specific synaptic mechanisms or transmitter identities. In addition, the habenula-to-cortex connection was switched off on anatomical grounds, although a fully connected model was favored on free energy in almost all circuits (Tables S3 and S4). The relative strengths of connections and the weak habenular influence on most monoaminergic nuclei were robust to model architecture.

The two cortical regions identified in the exploratory analysis were sensorimotor areas without established direct projections to the habenula. Moreover, the moderation analysis did not identify the ACC, despite its functional coupling with the habenula and all four monoaminergic nuclei. This is not necessarily inconsistent, as moderation specifically tests whether cortico-monoaminergic coupling varies as a function of habenula activity. For the same reason, the signs of moderation effects and of effective connectivity estimates, which capture directed influences between regions, are not expected to coincide.

Finally, the replication cohort was acquired at lower magnetic field strength and with less extensive physiological noise correction, potentially reducing the spatial specificity of the habenula signal (Surroca-López et al., 2026). These methodological differences may explain why retained connections replicated only partly. Nevertheless, the relative strengths of connections across monoaminergic systems replicated, suggesting that this aspect of circuit organization is robust to differences in acquisition.

### Conclusion

At rest, circuits linking the habenula and monoaminergic nuclei with the ACC or sensorimotor cortex exhibited distinct patterns of effective connectivity across monoaminergic systems. The habenula was not favored as a relay of cortical influences on monoaminergic nuclei in a restricted comparison of serial motifs, and its influence on most nuclei was weak. In line with task-based evidence, our findings suggest that habenular regulation of monoaminergic output might be mainly recruited by behavioral demands rather than exerted tonically. The present findings provide a reference for investigating altered cortico-habenular-monoaminergic connectivity in clinical populations and its modulation by treatments such as ketamine.

## Author Contributions

ASL, TS and CSM conceived the general concept of this study and designed the analyses. PHK, BJH, KLF, PS, RMB, BAM, RKG and TS aided with data collection and the crafting of the imaging protocol for the 7T cohort; CSM and MAF designed the 3T study and its protocol, and VDA, PCE, AJS, IMZ and CSaM collected the 3T data. ASL conducted the data analysis using analytic tools contributed by PHK and MDG. TS and CSM provided supervision throughout the study. ASL wrote the original draft of the manuscript. All authors contributed to, revised and approved the final manuscript.

## Acknowledgments

The 7T cohort was supported by the National Health and Medical Research Council of Australia (NHMRC)/Medical Research Future Fund (MRFF) Investigator Grant (MRF1193736), a Brain & Behavior Research Foundation (BBRF) Young Investigator Grant and a University of Melbourne McKenzie Fellowship to TS. The 3T cohort was supported by the Instituto de Salud Carlos III (ISCIII) [PI16/00889, PI16/00144, PI19/01171, PI19/00272], FEDER funds/European Regional Development Fund ("a way to build Europe"), the Departament de Salut, Generalitat de Catalunya [PERIS SLT006/17/249], the Agència de Gestió d’Ajuts Universitaris i de Recerca [2021 SGR 01017], the European Union’s Horizon 2020 research and innovation programme under the Marie Skłodowska-Curie grant agreement No. 714673, and Fundación Bancaria "la Caixa" to CSM and MAF. ASL is supported by an FPU predoctoral fellowship from the Spanish Ministry of Science, Innovation and Universities (Ministerio de Ciencia, Innovación y Universidades) [FPU23/00932]. FMO is supported by an FPI predoctoral fellowship from the Spanish State Research Agency (Agencia Estatal de Investigación, AEI) and the European Social Fund Plus (FSE+) [PREP2022-001076]. VDA is supported by a Sara Borrell contract (CD25/00029) from the Instituto de Salud Carlos III (ISCIII), co-funded by the European Social Fund Plus (FSE+). TS is supported by an NHMRC Investigator Grant (GNT2040972). CSM is supported by the Spanish State Research Agency (PID2022-139081OB-C22) and the Fundació La Marató de TV3 [202201 30 31 32 33]. The Institute of Neurosciences of the University of Barcelona is a María de Maeztu Unit of Excellence (CEX2021-001159-M) of the Spanish Ministry of Science and Innovation.

We acknowledge the technical and scientific assistance of the Australian National Imaging Facility, a National Collaborative Research Infrastructure Strategy (NCRIS) capability at the Melbourne Brain Centre Imaging Unit (MBCIU), The University of Melbourne. The multiband fMRI sequence was generously supported by a research collaboration agreement with CMRR, the University of Minnesota, and Siemens Healthineers (Germany) provided the MP2RAGE sequence. We thank the CERCA Programme/Generalitat de Catalunya for institutional support. This research was supported by The University of Melbourne’s Research Computing Services and the Petascale Campus. Claude Opus 5.5 (Anthropic) was used to assist with language editing and coding; the authors reviewed and take full responsibility for all content.

