## Supplementary material document for "System-specific effective connectivity in human cortico-habenular-monoaminergic circuits at rest"

Legend for Tables S1–S4: *Ep*, posterior expectation (Hz); *CI*, 95% credible interval from the posterior covariance of the full model; *Pp*, posterior probability after Bayesian model reduction and averaging (retained at $Pp > 0.95$); *CV*, number of five-fold cross-validation folds retaining the connection (retained parameters only). Self-connections are reported as rates in Hz, with intervals on the same scale. In Tables S2 and S4, values are male minus female, so a positive value indicates a more positive estimate in males or, on the diagonal, weaker self-inhibition in males; diagonal intervals were obtained by sampling the joint posterior of the two parameters forming the difference.

**Table S1.** Effective connectivity in the a priori ACC circuits and the exploratory circuits.

| Circuit | Connection | 7T Ep | 7T 95% CI | 7T Pp | 7T CV | 3T Ep | 3T 95% CI | 3T Pp | 3T CV |
|---|---|---|---|---|---|---|---|---|---|
| ACC–Hb–LC | Hb self | -0.843 | [-0.919, -0.774] | 1.000 | 5/5 | -0.973 | [-1.008, -0.940] | 1.000 | 5/5 |
| | Hb → LC | -0.151 | [-0.255, -0.046] | 0.965 | 2/5 | -0.107 | [-0.133, -0.082] | 1.000 | 5/5 |
| | LC → Hb | -0.545 | [-0.655, -0.435] | 1.000 | 5/5 | -0.202 | [-0.236, -0.168] | 1.000 | 5/5 |
| | LC self | -0.787 | [-0.869, -0.714] | 1.000 | 5/5 | -1.110 | [-1.154, -1.068] | 1.000 | 5/5 |
| | LC → ACC | -0.196 | [-0.299, -0.092] | 0.997 | 4/5 | -0.000 | [-0.031, 0.031] | 0.000 | – |
| | ACC → Hb | -0.451 | [-0.541, -0.360] | 1.000 | 5/5 | -0.323 | [-0.359, -0.286] | 1.000 | 5/5 |
| | ACC → LC | -0.312 | [-0.400, -0.223] | 1.000 | 5/5 | -0.318 | [-0.360, -0.277] | 1.000 | 5/5 |
| | ACC self | -1.034 | [-1.127, -0.948] | 1.000 | 5/5 | -1.201 | [-1.265, -1.141] | 1.000 | 5/5 |
| ACC–Hb–DR | Hb self | -0.937 | [-1.034, -0.850] | 1.000 | 5/5 | -0.957 | [-0.992, -0.922] | 1.000 | 5/5 |
| | Hb → DR | -0.657 | [-0.790, -0.523] | 1.000 | 5/5 | -0.118 | [-0.139, -0.097] | 1.000 | 5/5 |
| | DR → Hb | -0.067 | [-0.168, 0.035] | 0.685 | – | -0.202 | [-0.237, -0.167] | 1.000 | 5/5 |
| | DR self | -0.871 | [-0.947, -0.802] | 1.000 | 5/5 | -1.142 | [-1.191, -1.094] | 1.000 | 5/5 |
| | DR → ACC | -0.000 | [-0.092, 0.092] | 0.000 | – | +0.000 | [-0.028, 0.028] | 0.000 | – |
| | ACC → Hb | -0.069 | [-0.170, 0.031] | 0.744 | – | -0.317 | [-0.353, -0.282] | 1.000 | 5/5 |
| | ACC → DR | -0.719 | [-0.848, -0.590] | 1.000 | 5/5 | -0.369 | [-0.410, -0.329] | 1.000 | 5/5 |
| | ACC self | -1.093 | [-1.209, -0.989] | 1.000 | 5/5 | -1.179 | [-1.240, -1.120] | 1.000 | 5/5 |
| ACC–Hb–VTA | Hb self | -1.026 | [-1.082, -0.972] | 1.000 | 5/5 | -0.822 | [-0.849, -0.797] | 1.000 | 5/5 |
| | Hb → VTA | -0.000 | [-0.055, 0.055] | 0.000 | – | -0.073 | [-0.090, -0.055] | 1.000 | 5/5 |
| | VTA → Hb | -1.266 | [-1.369, -1.164] | 1.000 | 5/5 | -0.486 | [-0.544, -0.428] | 1.000 | 5/5 |
| | VTA self | -2.400 | [-2.681, -2.148] | 1.000 | 5/5 | -2.637 | [-2.800, -2.483] | 1.000 | 5/5 |
| | VTA → ACC | -1.031 | [-1.142, -0.919] | 1.000 | 5/5 | -0.294 | [-0.355, -0.234] | 1.000 | 5/5 |
| | ACC → Hb | -0.249 | [-0.314, -0.184] | 1.000 | 5/5 | -0.164 | [-0.195, -0.133] | 1.000 | 5/5 |
| | ACC → VTA | -0.000 | [-0.058, 0.058] | 0.000 | – | -0.216 | [-0.256, -0.176] | 1.000 | 5/5 |
| | ACC self | -1.183 | [-1.263, -1.108] | 1.000 | 5/5 | -1.047 | [-1.091, -1.004] | 1.000 | 5/5 |
| ACC–Hb–SN | Hb self | -1.028 | [-1.084, -0.974] | 1.000 | 5/5 | -0.809 | [-0.837, -0.783] | 1.000 | 5/5 |
| | Hb → SN | +0.062 | [0.008, 0.117] | 0.858 | – | -0.040 | [-0.060, -0.021] | 0.996 | 4/5 |
| | SN → Hb | -1.285 | [-1.386, -1.185] | 1.000 | 5/5 | -0.484 | [-0.554, -0.414] | 1.000 | 5/5 |
| | SN self | -3.304 | [-3.631, -3.006] | 1.000 | 5/5 | -3.234 | [-3.423, -3.056] | 1.000 | 5/5 |
| | SN → ACC | -1.167 | [-1.273, -1.061] | 1.000 | 5/5 | -0.408 | [-0.476, -0.340] | 1.000 | 5/5 |
| | ACC → Hb | -0.220 | [-0.282, -0.158] | 1.000 | 5/5 | -0.151 | [-0.180, -0.122] | 1.000 | 5/5 |
| | ACC → SN | -0.062 | [-0.113, -0.012] | 0.886 | – | -0.223 | [-0.264, -0.181] | 1.000 | 5/5 |
| | ACC self | -1.158 | [-1.237, -1.084] | 1.000 | 5/5 | -1.044 | [-1.087, -1.003] | 1.000 | 5/5 |
| Hb–LC–lPreCG | Hb self | -1.196 | [-1.277, -1.120] | 1.000 | 5/5 | -0.899 | [-0.930, -0.868] | 1.000 | 5/5 |
| | Hb → LC | -0.152 | [-0.248, -0.057] | 0.984 | 2/5 | -0.060 | [-0.080, -0.040] | 1.000 | 5/5 |
| | LC → Hb | -0.573 | [-0.674, -0.473] | 1.000 | 5/5 | -0.142 | [-0.166, -0.117] | 1.000 | 5/5 |
| | LC self | -1.040 | [-1.135, -0.953] | 1.000 | 5/5 | -1.038 | [-1.077, -1.001] | 1.000 | 5/5 |
| | LC → lPreCG | +0.000 | [-0.068, 0.068] | 0.000 | – | -0.042 | [-0.069, -0.015] | 0.958 | 3/5 |
| | lPreCG → Hb | -1.119 | [-1.222, -1.017] | 1.000 | 5/5 | -0.541 | [-0.603, -0.480] | 1.000 | 5/5 |
| | lPreCG → LC | -0.849 | [-0.958, -0.741] | 1.000 | 5/5 | -0.518 | [-0.578, -0.458] | 1.000 | 5/5 |
| | lPreCG self | -2.599 | [-2.820, -2.395] | 1.000 | 5/5 | -2.208 | [-2.365, -2.061] | 1.000 | 5/5 |
| Hb–LC–lPoG | Hb self | -0.951 | [-1.033, -0.875] | 1.000 | 5/5 | -0.903 | [-0.935, -0.872] | 1.000 | 5/5 |
| | Hb → LC | -0.153 | [-0.254, -0.051] | 0.973 | 2/5 | -0.094 | [-0.124, -0.064] | 1.000 | 5/5 |
| | LC → Hb | -0.393 | [-0.499, -0.286] | 1.000 | 5/5 | -0.164 | [-0.193, -0.135] | 1.000 | 5/5 |
| | LC self | -0.859 | [-0.954, -0.774] | 1.000 | 5/5 | -1.043 | [-1.093, -0.996] | 1.000 | 5/5 |
| | LC → lPoG | -0.238 | [-0.329, -0.147] | 1.000 | 5/5 | -0.028 | [-0.059, 0.003] | 0.707 | – |
| | lPoG → Hb | -0.526 | [-0.615, -0.438] | 1.000 | 5/5 | -0.394 | [-0.449, -0.339] | 1.000 | 5/5 |
| | lPoG → LC | -0.271 | [-0.371, -0.170] | 1.000 | 5/5 | -0.424 | [-0.471, -0.376] | 1.000 | 5/5 |
| | lPoG self | -1.076 | [-1.168, -0.991] | 1.000 | 5/5 | -1.256 | [-1.359, -1.160] | 1.000 | 5/5 |

**Table S2.** Sex effects in effective connectivity in the a priori ACC circuits and the exploratory circuits.

| Circuit | Connection | 7T Ep | 7T 95% CI | 7T Pp | 7T CV | 3T Ep | 3T 95% CI | 3T Pp | 3T CV |
|---|---|---|---|---|---|---|---|---|---|
| ACC–Hb–LC | Hb self | +0.292 | [0.151, 0.449] | 0.999 | 4/5 | -0.000 | [-0.112, 0.024] | 0.000 | – |
| | Hb → LC | -0.506 | [-0.716, -0.297] | 1.000 | 5/5 | -0.000 | [-0.051, 0.051] | 0.000 | – |
| | LC → Hb | +0.562 | [0.341, 0.783] | 1.000 | 5/5 | +0.000 | [-0.068, 0.068] | 0.000 | – |
| | LC self | -0.000 | [-0.245, 0.067] | 0.000 | – | -0.000 | [-0.044, 0.129] | 0.000 | – |
| | LC → ACC | +0.379 | [0.172, 0.586] | 0.996 | 4/5 | +0.000 | [-0.063, 0.063] | 0.000 | – |
| | ACC → Hb | +0.123 | [-0.058, 0.303] | 0.706 | – | -0.000 | [-0.073, 0.073] | 0.000 | – |
| | ACC → LC | -0.545 | [-0.722, -0.368] | 1.000 | 5/5 | +0.000 | [-0.084, 0.084] | 0.000 | – |
| | ACC self | +0.000 | [-0.097, 0.261] | 0.000 | – | +0.197 | [0.079, 0.329] | 0.976 | 2/5 |
| ACC–Hb–DR | Hb self | -0.480 | [-0.686, -0.293] | 1.000 | 5/5 | -0.000 | [-0.121, 0.019] | 0.000 | – |
| | Hb → DR | +0.000 | [-0.267, 0.267] | 0.000 | – | -0.000 | [-0.042, 0.042] | 0.000 | – |
| | DR → Hb | +0.000 | [-0.203, 0.203] | 0.000 | – | -0.000 | [-0.070, 0.070] | 0.000 | – |
| | DR self | -0.000 | [-0.196, 0.097] | 0.000 | – | +0.000 | [-0.086, 0.107] | 0.000 | – |
| | DR → ACC | +0.000 | [-0.185, 0.185] | 0.000 | – | -0.000 | [-0.055, 0.055] | 0.000 | – |
| | ACC → Hb | +0.000 | [-0.201, 0.201] | 0.000 | – | +0.000 | [-0.071, 0.071] | 0.000 | – |
| | ACC → DR | -0.000 | [-0.257, 0.257] | 0.000 | – | -0.000 | [-0.081, 0.081] | 0.000 | – |
| | ACC self | -0.127 | [-0.423, 0.022] | 0.647 | – | +0.207 | [0.083, 0.325] | 0.989 | 4/5 |
| ACC–Hb–VTA | Hb self | -0.000 | [-0.090, 0.131] | 0.000 | – | -0.081 | [-0.133, -0.029] | 0.956 | 3/5 |
| | Hb → VTA | +0.000 | [-0.109, 0.109] | 0.000 | – | +0.000 | [-0.035, 0.035] | 0.000 | – |
| | VTA → Hb | +0.000 | [-0.205, 0.205] | 0.000 | – | -0.000 | [-0.116, 0.116] | 0.000 | – |
| | VTA self | +0.330 | [-0.044, 1.037] | 0.693 | – | -0.000 | [-0.174, 0.463] | 0.000 | – |
| | VTA → ACC | -0.000 | [-0.223, 0.223] | 0.367 | – | -0.000 | [-0.121, 0.121] | 0.000 | – |
| | ACC → Hb | +0.000 | [-0.130, 0.130] | 0.000 | – | +0.000 | [-0.062, 0.062] | 0.000 | – |
| | ACC → VTA | +0.000 | [-0.116, 0.116] | 0.000 | – | +0.072 | [-0.008, 0.152] | 0.738 | – |
| | ACC self | +0.000 | [-0.109, 0.203] | 0.000 | – | +0.093 | [0.028, 0.204] | 0.819 | – |
| ACC–Hb–SN | Hb self | +0.000 | [-0.175, 0.044] | 0.000 | – | -0.056 | [-0.119, -0.010] | 0.750 | – |
| | Hb → SN | +0.000 | [-0.109, 0.109] | 0.000 | – | +0.000 | [-0.040, 0.040] | 0.000 | – |
| | SN → Hb | +0.000 | [-0.201, 0.201] | 0.000 | – | +0.000 | [-0.140, 0.140] | 0.000 | – |
| | SN self | -0.000 | [-0.651, 0.598] | 0.000 | – | +0.178 | [-0.033, 0.701] | 0.521 | – |
| | SN → ACC | +0.411 | [0.199, 0.623] | 0.998 | 3/5 | -0.055 | [-0.192, 0.081] | 0.525 | – |
| | ACC → Hb | -0.000 | [-0.124, 0.124] | 0.000 | – | -0.000 | [-0.058, 0.058] | 0.000 | – |
| | ACC → SN | -0.082 | [-0.183, 0.020] | 0.712 | – | +0.117 | [0.033, 0.200] | 0.926 | – |
| | ACC self | +0.000 | [-0.181, 0.126] | 0.000 | – | +0.098 | [0.027, 0.196] | 0.833 | – |
| Hb–LC–lPreCG | Hb self | -0.000 | [-0.066, 0.249] | 0.000 | – | -0.060 | [-0.126, -0.002] | 0.777 | – |
| | Hb → LC | -0.257 | [-0.447, -0.066] | 0.954 | 2/5 | -0.000 | [-0.040, 0.040] | 0.000 | – |
| | LC → Hb | +0.439 | [0.238, 0.640] | 1.000 | 5/5 | -0.000 | [-0.049, 0.049] | 0.000 | – |
| | LC self | -0.000 | [-0.223, 0.141] | 0.000 | – | +0.000 | [-0.012, 0.139] | 0.000 | – |
| | LC → lPreCG | +0.218 | [0.082, 0.354] | 0.981 | 4/5 | +0.000 | [-0.054, 0.054] | 0.000 | – |
| | lPreCG → Hb | +0.153 | [-0.052, 0.358] | 0.741 | – | -0.000 | [-0.123, 0.123] | 0.000 | – |
| | lPreCG → LC | -0.358 | [-0.576, -0.141] | 0.990 | 3/5 | +0.184 | [0.064, 0.303] | 0.965 | 3/5 |
| | lPreCG self | +0.000 | [-0.360, 0.490] | 0.000 | – | +0.000 | [-0.096, 0.518] | 0.000 | – |
| Hb–LC–lPoG | Hb self | +0.325 | [0.163, 0.490] | 0.999 | 5/5 | +0.000 | [-0.020, 0.108] | 0.000 | – |
| | Hb → LC | -0.398 | [-0.602, -0.194] | 0.998 | 4/5 | +0.000 | [-0.060, 0.060] | 0.000 | – |
| | LC → Hb | +0.628 | [0.415, 0.840] | 1.000 | 5/5 | -0.000 | [-0.059, 0.059] | 0.000 | – |
| | LC self | +0.000 | [-0.227, 0.136] | 0.000 | – | +0.160 | [0.081, 0.278] | 0.983 | 2/5 |
| | LC → lPoG | +0.000 | [-0.182, 0.182] | 0.000 | – | -0.000 | [-0.062, 0.062] | 0.000 | – |
| | lPoG → Hb | +0.472 | [0.295, 0.649] | 1.000 | 5/5 | -0.000 | [-0.110, 0.110] | 0.000 | – |
| | lPoG → LC | +0.000 | [-0.201, 0.201] | 0.000 | – | +0.071 | [-0.023, 0.166] | 0.661 | – |
| | lPoG self | +0.320 | [0.138, 0.499] | 0.994 | 3/5 | +0.159 | [0.030, 0.432] | 0.761 | – |

**Table S3.** Effective connectivity in the a priori ACC circuits and the exploratory circuits under the fully connected model.

| Circuit | Connection | 7T Ep | 7T 95% CI | 7T Pp | 7T CV | 3T Ep | 3T 95% CI | 3T Pp | 3T CV |
|---|---|---|---|---|---|---|---|---|---|
| ACC–Hb–LC | Hb self | -0.687 | [-0.747, -0.631] | 1.000 | 5/5 | -0.916 | [-0.948, -0.884] | 1.000 | 5/5 |
| | Hb → LC | -0.000 | [-0.092, 0.092] | 0.000 | – | -0.100 | [-0.124, -0.076] | 1.000 | 5/5 |
| | Hb → ACC | +0.182 | [0.115, 0.250] | 1.000 | 5/5 | -0.020 | [-0.047, 0.006] | 0.622 | – |
| | LC → Hb | -0.513 | [-0.630, -0.396] | 1.000 | 5/5 | -0.163 | [-0.193, -0.132] | 1.000 | 5/5 |
| | LC self | -0.723 | [-0.803, -0.651] | 1.000 | 5/5 | -1.059 | [-1.101, -1.018] | 1.000 | 5/5 |
| | LC → ACC | +0.000 | [-0.090, 0.090] | 0.000 | – | -0.061 | [-0.091, -0.031] | 0.997 | 4/5 |
| | ACC → Hb | -0.598 | [-0.694, -0.502] | 1.000 | 5/5 | -0.249 | [-0.287, -0.212] | 1.000 | 5/5 |
| | ACC → LC | -0.352 | [-0.440, -0.264] | 1.000 | 5/5 | -0.265 | [-0.308, -0.223] | 1.000 | 5/5 |
| | ACC self | -0.858 | [-0.937, -0.784] | 1.000 | 5/5 | -1.159 | [-1.225, -1.097] | 1.000 | 5/5 |
| ACC–Hb–DR | Hb self | -0.770 | [-0.847, -0.700] | 1.000 | 5/5 | -0.908 | [-0.940, -0.876] | 1.000 | 5/5 |
| | Hb → DR | -0.541 | [-0.667, -0.416] | 1.000 | 5/5 | -0.099 | [-0.121, -0.078] | 1.000 | 5/5 |
| | Hb → ACC | +0.273 | [0.185, 0.362] | 1.000 | 5/5 | -0.047 | [-0.072, -0.023] | 0.993 | 3/5 |
| | DR → Hb | -0.135 | [-0.247, -0.023] | 0.924 | – | -0.169 | [-0.201, -0.137] | 1.000 | 5/5 |
| | DR self | -0.808 | [-0.880, -0.742] | 1.000 | 5/5 | -1.090 | [-1.134, -1.047] | 1.000 | 5/5 |
| | DR → ACC | +0.054 | [-0.024, 0.132] | 0.668 | – | -0.073 | [-0.104, -0.041] | 1.000 | 5/5 |
| | ACC → Hb | -0.398 | [-0.503, -0.292] | 1.000 | 5/5 | -0.235 | [-0.266, -0.204] | 1.000 | 5/5 |
| | ACC → DR | -0.673 | [-0.802, -0.544] | 1.000 | 5/5 | -0.285 | [-0.326, -0.245] | 1.000 | 5/5 |
| | ACC self | -0.950 | [-1.045, -0.863] | 1.000 | 5/5 | -1.174 | [-1.239, -1.113] | 1.000 | 5/5 |
| ACC–Hb–VTA | Hb self | -0.766 | [-0.814, -0.720] | 1.000 | 5/5 | -0.803 | [-0.826, -0.780] | 1.000 | 5/5 |
| | Hb → VTA | +0.092 | [0.043, 0.141] | 0.995 | 5/5 | -0.080 | [-0.097, -0.063] | 1.000 | 5/5 |
| | Hb → ACC | +0.146 | [0.086, 0.207] | 1.000 | 5/5 | -0.041 | [-0.059, -0.023] | 1.000 | 4/5 |
| | VTA → Hb | -1.411 | [-1.525, -1.297] | 1.000 | 5/5 | -0.474 | [-0.529, -0.420] | 1.000 | 5/5 |
| | VTA self | -2.126 | [-2.358, -1.916] | 1.000 | 5/5 | -2.621 | [-2.781, -2.470] | 1.000 | 5/5 |
| | VTA → ACC | -0.678 | [-0.769, -0.586] | 1.000 | 5/5 | -0.451 | [-0.514, -0.388] | 1.000 | 5/5 |
| | ACC → Hb | -0.437 | [-0.518, -0.356] | 1.000 | 5/5 | -0.143 | [-0.169, -0.116] | 1.000 | 5/5 |
| | ACC → VTA | +0.093 | [0.033, 0.154] | 0.970 | 3/5 | -0.173 | [-0.208, -0.139] | 1.000 | 5/5 |
| | ACC self | -0.856 | [-0.917, -0.799] | 1.000 | 5/5 | -1.064 | [-1.115, -1.015] | 1.000 | 5/5 |
| ACC–Hb–SN | Hb self | -0.759 | [-0.805, -0.717] | 1.000 | 5/5 | -0.785 | [-0.810, -0.761] | 1.000 | 5/5 |
| | Hb → SN | +0.081 | [0.033, 0.129] | 0.983 | 3/5 | -0.057 | [-0.075, -0.039] | 1.000 | 5/5 |
| | Hb → ACC | +0.117 | [0.059, 0.175] | 0.998 | 3/5 | -0.028 | [-0.045, -0.011] | 0.959 | 2/5 |
| | SN → Hb | -1.286 | [-1.413, -1.158] | 1.000 | 5/5 | -0.458 | [-0.515, -0.400] | 1.000 | 5/5 |
| | SN self | -2.787 | [-3.079, -2.522] | 1.000 | 5/5 | -3.219 | [-3.404, -3.044] | 1.000 | 5/5 |
| | SN → ACC | -0.794 | [-0.884, -0.703] | 1.000 | 5/5 | -0.474 | [-0.534, -0.413] | 1.000 | 5/5 |
| | ACC → Hb | -0.402 | [-0.477, -0.328] | 1.000 | 5/5 | -0.135 | [-0.160, -0.109] | 1.000 | 5/5 |
| | ACC → SN | -0.000 | [-0.057, 0.057] | 0.000 | – | -0.210 | [-0.242, -0.178] | 1.000 | 5/5 |
| | ACC self | -0.914 | [-0.980, -0.852] | 1.000 | 5/5 | -1.060 | [-1.108, -1.015] | 1.000 | 5/5 |
| Hb–LC–lPreCG | Hb self | -1.016 | [-1.093, -0.944] | 1.000 | 5/5 | -0.853 | [-0.883, -0.823] | 1.000 | 5/5 |
| | Hb → LC | -0.000 | [-0.095, 0.095] | 0.000 | – | -0.065 | [-0.084, -0.047] | 1.000 | 5/5 |
| | Hb → lPreCG | +0.189 | [0.129, 0.250] | 1.000 | 5/5 | -0.063 | [-0.081, -0.045] | 1.000 | 5/5 |
| | LC → Hb | -0.659 | [-0.767, -0.551] | 1.000 | 5/5 | -0.118 | [-0.140, -0.097] | 1.000 | 5/5 |
| | LC self | -0.855 | [-0.946, -0.773] | 1.000 | 5/5 | -1.003 | [-1.040, -0.968] | 1.000 | 5/5 |
| | LC → lPreCG | +0.099 | [0.028, 0.171] | 0.946 | – | -0.101 | [-0.124, -0.077] | 1.000 | 5/5 |
| | lPreCG → Hb | -1.335 | [-1.449, -1.221] | 1.000 | 5/5 | -0.409 | [-0.462, -0.356] | 1.000 | 5/5 |
| | lPreCG → LC | -0.792 | [-0.912, -0.671] | 1.000 | 5/5 | -0.445 | [-0.497, -0.392] | 1.000 | 5/5 |
| | lPreCG self | -1.915 | [-2.095, -1.751] | 1.000 | 5/5 | -2.221 | [-2.385, -2.069] | 1.000 | 5/5 |
| Hb–LC–lPoG | Hb self | -0.674 | [-0.740, -0.614] | 1.000 | 5/5 | -0.817 | [-0.851, -0.785] | 1.000 | 5/5 |
| | Hb → LC | -0.183 | [-0.289, -0.078] | 0.992 | 3/5 | -0.075 | [-0.105, -0.044] | 1.000 | 5/5 |
| | Hb → lPoG | -0.189 | [-0.267, -0.111] | 1.000 | 5/5 | -0.076 | [-0.103, -0.049] | 1.000 | 5/5 |
| | LC → Hb | -0.283 | [-0.398, -0.167] | 1.000 | 5/5 | -0.142 | [-0.177, -0.106] | 1.000 | 5/5 |
| | LC self | -0.827 | [-0.916, -0.747] | 1.000 | 5/5 | -0.959 | [-1.005, -0.914] | 1.000 | 5/5 |
| | LC → lPoG | -0.242 | [-0.321, -0.162] | 1.000 | 5/5 | -0.110 | [-0.146, -0.074] | 1.000 | 5/5 |
| | lPoG → Hb | -0.316 | [-0.413, -0.219] | 1.000 | 5/5 | -0.280 | [-0.334, -0.227] | 1.000 | 5/5 |
| | lPoG → LC | -0.235 | [-0.328, -0.141] | 1.000 | 5/5 | -0.316 | [-0.364, -0.268] | 1.000 | 5/5 |
| | lPoG self | -0.940 | [-1.036, -0.852] | 1.000 | 5/5 | -1.235 | [-1.340, -1.139] | 1.000 | 5/5 |

Model evidence for the fully connected model relative to the main-text model (free-energy difference from Bayesian model reduction, in nats; positive values favor the fully connected model): LC, DR, VTA, SN, lPreCG and lPoG circuits, +12.5, +16.3, +9.4, +5.4, +16.7 and +9.7 in the 7T cohort and −1.3, +2.7, +5.8, +0.5, +18.9 and +11.4 in the 3T cohort.

**Table S4.** Sex effects in effective connectivity in the a priori ACC circuits and the exploratory circuits under the fully connected model.

| Circuit | Connection | 7T Ep | 7T 95% CI | 7T Pp | 7T CV | 3T Ep | 3T 95% CI | 3T Pp | 3T CV |
|---|---|---|---|---|---|---|---|---|---|
| ACC–Hb–LC | Hb self | +0.115 | [-0.001, 0.234] | 0.839 | – | -0.000 | [-0.064, 0.064] | 0.000 | – |
| | Hb → LC | -0.397 | [-0.580, -0.214] | 1.000 | 5/5 | +0.000 | [-0.048, 0.048] | 0.000 | – |
| | Hb → ACC | +0.000 | [-0.135, 0.135] | 0.000 | – | +0.000 | [-0.053, 0.053] | 0.000 | – |
| | LC → Hb | +0.368 | [0.134, 0.602] | 0.984 | 2/5 | -0.000 | [-0.061, 0.061] | 0.000 | – |
| | LC self | -0.062 | [-0.215, 0.090] | 0.534 | – | +0.000 | [-0.083, 0.083] | 0.000 | – |
| | LC → ACC | -0.000 | [-0.181, 0.181] | 0.000 | – | -0.000 | [-0.060, 0.060] | 0.000 | – |
| | ACC → Hb | +0.000 | [-0.192, 0.192] | 0.000 | – | -0.000 | [-0.075, 0.075] | 0.000 | – |
| | ACC → LC | -0.327 | [-0.502, -0.151] | 0.996 | 3/5 | +0.000 | [-0.084, 0.084] | 0.000 | – |
| | ACC self | +0.000 | [-0.154, 0.154] | 0.000 | – | +0.208 | [0.080, 0.337] | 0.982 | 3/5 |
| ACC–Hb–DR | Hb self | -0.381 | [-0.542, -0.231] | 1.000 | 4/5 | +0.000 | [-0.064, 0.064] | 0.000 | – |
| | Hb → DR | -0.000 | [-0.251, 0.251] | 0.000 | – | +0.000 | [-0.044, 0.044] | 0.000 | – |
| | Hb → ACC | -0.000 | [-0.177, 0.177] | 0.000 | – | +0.000 | [-0.049, 0.049] | 0.000 | – |
| | DR → Hb | +0.128 | [-0.096, 0.351] | 0.665 | – | +0.000 | [-0.063, 0.063] | 0.000 | – |
| | DR self | -0.000 | [-0.138, 0.138] | 0.000 | – | -0.000 | [-0.088, 0.088] | 0.000 | – |
| | DR → ACC | -0.061 | [-0.217, 0.095] | 0.518 | – | +0.000 | [-0.062, 0.062] | 0.000 | – |
| | ACC → Hb | -0.098 | [-0.309, 0.113] | 0.588 | – | +0.000 | [-0.062, 0.062] | 0.000 | – |
| | ACC → DR | -0.000 | [-0.258, 0.258] | 0.000 | – | +0.000 | [-0.081, 0.081] | 0.000 | – |
| | ACC self | -0.316 | [-0.509, -0.132] | 0.992 | 3/5 | +0.132 | [0.005, 0.259] | 0.819 | – |
| ACC–Hb–VTA | Hb self | +0.000 | [-0.095, 0.094] | 0.000 | – | -0.061 | [-0.108, -0.015] | 0.895 | – |
| | Hb → VTA | +0.000 | [-0.098, 0.098] | 0.000 | – | -0.000 | [-0.035, 0.035] | 0.000 | – |
| | Hb → ACC | +0.000 | [-0.121, 0.121] | 0.000 | – | -0.000 | [-0.035, 0.035] | 0.000 | – |
| | VTA → Hb | -0.000 | [-0.228, 0.228] | 0.000 | – | -0.000 | [-0.108, 0.108] | 0.000 | – |
| | VTA self | +0.000 | [-0.444, 0.442] | 0.000 | – | +0.000 | [-0.311, 0.313] | 0.000 | – |
| | VTA → ACC | -0.087 | [-0.270, 0.096] | 0.585 | – | -0.000 | [-0.126, 0.126] | 0.000 | – |
| | ACC → Hb | -0.072 | [-0.234, 0.090] | 0.543 | – | +0.000 | [-0.053, 0.053] | 0.000 | – |
| | ACC → VTA | +0.000 | [-0.121, 0.121] | 0.000 | – | +0.088 | [0.019, 0.158] | 0.873 | – |
| | ACC self | -0.128 | [-0.248, -0.009] | 0.863 | – | +0.102 | [0.003, 0.202] | 0.800 | – |
| ACC–Hb–SN | Hb self | -0.119 | [-0.208, -0.030] | 0.929 | – | -0.040 | [-0.088, 0.009] | 0.678 | – |
| | Hb → SN | -0.000 | [-0.095, 0.095] | 0.000 | – | +0.000 | [-0.036, 0.036] | 0.000 | – |
| | Hb → ACC | -0.000 | [-0.117, 0.117] | 0.000 | – | -0.000 | [-0.034, 0.034] | 0.000 | – |
| | SN → Hb | -0.000 | [-0.255, 0.255] | 0.000 | – | +0.000 | [-0.116, 0.116] | 0.000 | – |
| | SN self | -0.000 | [-0.561, 0.558] | 0.000 | – | +0.226 | [-0.133, 0.586] | 0.608 | – |
| | SN → ACC | +0.249 | [0.068, 0.429] | 0.952 | 3/5 | -0.000 | [-0.121, 0.121] | 0.000 | – |
| | ACC → Hb | +0.000 | [-0.149, 0.149] | 0.000 | – | -0.000 | [-0.051, 0.051] | 0.000 | – |
| | ACC → SN | +0.000 | [-0.115, 0.115] | 0.000 | – | +0.117 | [0.053, 0.181] | 0.989 | 2/5 |
| | ACC self | -0.143 | [-0.272, -0.015] | 0.865 | – | +0.116 | [0.023, 0.209] | 0.877 | – |
| Hb–LC–lPreCG | Hb self | +0.228 | [0.079, 0.380] | 0.971 | 2/5 | -0.000 | [-0.059, 0.059] | 0.000 | – |
| | Hb → LC | -0.220 | [-0.411, -0.029] | 0.890 | – | -0.000 | [-0.037, 0.037] | 0.000 | – |
| | Hb → lPreCG | +0.000 | [-0.121, 0.121] | 0.000 | – | -0.000 | [-0.036, 0.036] | 0.000 | – |
| | LC → Hb | +0.520 | [0.305, 0.736] | 1.000 | 5/5 | +0.000 | [-0.043, 0.043] | 0.000 | – |
| | LC self | +0.000 | [-0.173, 0.174] | 0.000 | – | +0.000 | [-0.072, 0.072] | 0.000 | – |
| | LC → lPreCG | +0.078 | [-0.065, 0.222] | 0.595 | – | +0.000 | [-0.047, 0.047] | 0.000 | – |
| | lPreCG → Hb | +0.437 | [0.210, 0.665] | 0.998 | 4/5 | +0.000 | [-0.107, 0.107] | 0.000 | – |
| | lPreCG → LC | -0.226 | [-0.466, 0.015] | 0.845 | – | +0.175 | [0.070, 0.280] | 0.981 | 3/5 |
| | lPreCG self | +0.000 | [-0.345, 0.344] | 0.000 | – | +0.000 | [-0.317, 0.316] | 0.000 | – |
| Hb–LC–lPoG | Hb self | +0.164 | [0.038, 0.293] | 0.936 | – | -0.000 | [-0.066, 0.066] | 0.000 | – |
| | Hb → LC | -0.283 | [-0.494, -0.072] | 0.950 | – | -0.000 | [-0.061, 0.061] | 0.000 | – |
| | Hb → lPoG | -0.000 | [-0.156, 0.156] | 0.000 | – | +0.000 | [-0.055, 0.055] | 0.000 | – |
| | LC → Hb | +0.089 | [-0.142, 0.321] | 0.538 | – | +0.000 | [-0.072, 0.072] | 0.000 | – |
| | LC self | -0.000 | [-0.169, 0.170] | 0.000 | – | +0.053 | [-0.039, 0.145] | 0.565 | – |
| | LC → lPoG | -0.000 | [-0.159, 0.159] | 0.000 | – | +0.149 | [0.077, 0.221] | 0.998 | 5/5 |
| | lPoG → Hb | +0.102 | [-0.092, 0.296] | 0.602 | – | -0.144 | [-0.252, -0.036] | 0.934 | – |
| | lPoG → LC | +0.000 | [-0.187, 0.187] | 0.000 | – | +0.000 | [-0.097, 0.097] | 0.000 | – |
| | lPoG self | +0.337 | [0.151, 0.531] | 0.996 | 4/5 | +0.252 | [0.052, 0.459] | 0.917 | – |

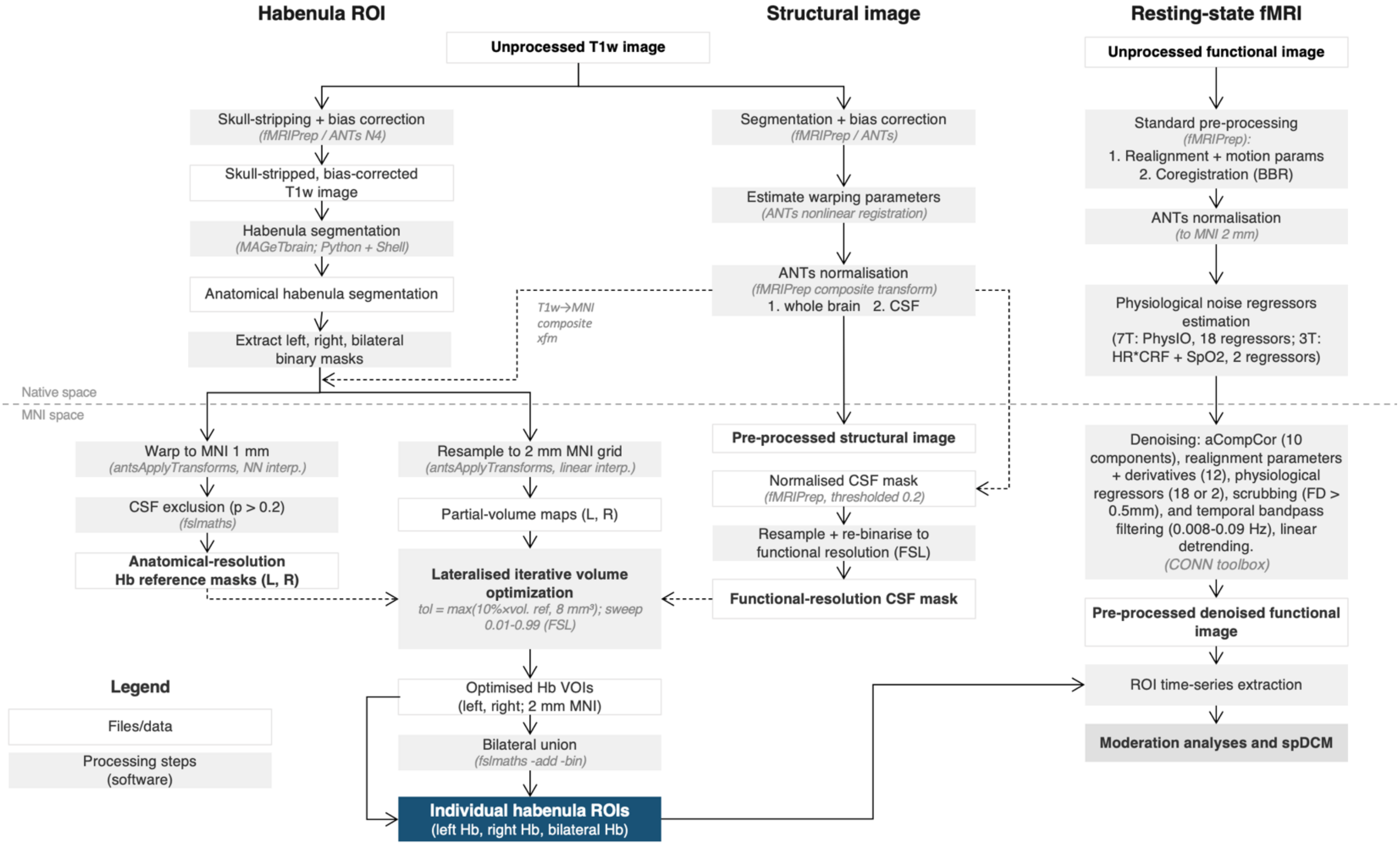



**Figure S1. Overview of the habenula ROI preparation pipeline.** Anatomical and resting-state functional MRI images were preprocessed using fMRIPrep (ANTs-based nonlinear registration to MNI152NLin2009cAsym). Anatomical images in native space were used to generate individualized habenula masks via the MAGeTbrain algorithm. fMRIPrep composite transforms (T1w→MNI) were used to warp native-space habenula masks to standard space. Normalized habenula and CSF masks were used in the lateralized iterative volume optimization procedure, applied independently to left and right habenula with a modified tolerance criterion (tolerance = max[10% × reference volume, 8 $mm^3$]) to account for voxel quantization at small volumes. The resulting left, right, and bilateral habenula ROIs in functional resolution (2 mm MNI) were imported into the CONN toolbox for time-series extraction and subsequent functional connectivity analyses. Denoising was performed in CONN in MNI space, comprising aCompCor (10 components), realignment parameters and derivatives (12), physiological regressors, scrubbing (FD > 0.5 mm or DVARS > 1.5 SD), and temporal bandpass filtering (0.008–0.09 Hz; 0.008 Hz high-pass only filtering for spectral dynamic causal modeling). The pipeline was applied identically to both cohorts, with three adaptations for the 3T dataset. Slice-timing correction was omitted for the 7T cohort (TR = 0.8 s) but applied for the 3T cohort (TR = 2.0 s). The 7T fMRIPrep pipeline provided subject-specific T1w and CSF probability maps at MNI 1 mm resolution directly; for the 3T cohort, the TemplateFlow MNI152NLin2009cAsym res-1 T1w was used as the 1 mm reference grid and the native-space CSF probability map was warped to MNI 1 mm using the same composite transform, yielding identical voxel geometry. Physiological noise was modeled using 18 PhysIO regressors for the 7T cohort (14 RETROICOR + 2 heart-rate variability + 2 respiratory volume per time, derived from concurrent pulse-oximeter and respiratory belt recordings); for the 3T cohort, which lacked continuous waveform recordings, 2 regressors were used (heart rate convolved with the cardiac response function + peripheral oxygen saturation). Figure adapted from Kung et al., 2025.

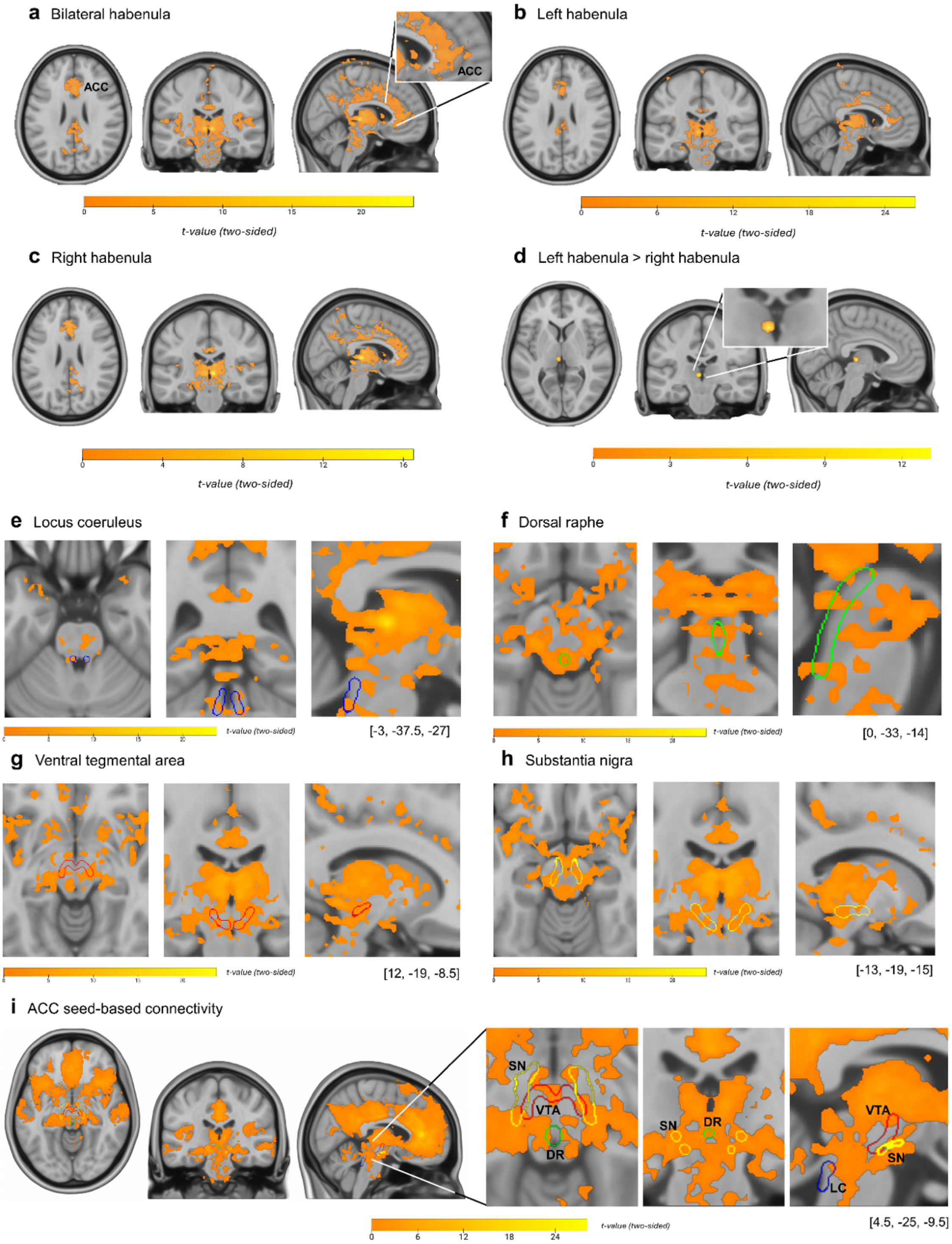


**Figure S2. Habenula and ACC seed-based connectivity in the 7T discovery cohort.** **a–c**, Whole-brain connectivity of bilateral (**a**), left (**b**) and right (**c**) habenula seeds ($n = 50$), thresholded at $pFWE < 0.05$ using threshold-free cluster enhancement (TFCE, 10,000 permutations) with 2 mm smoothing, displayed at MNI coordinates 5, −22, 26. The inset in **a** shows the ACC cluster that defined the cortical node of the ACC circuits (peak MNI +2, +36, +8; in the voxelwise analysis at FDR-corrected $p < 0.05$, peak $T(49) = 7.57$ and 203 voxels). **d**, Left > right habenula contrast; no differences apart from a small cluster at the contralateral habenula (MNI −2.5, −24, 2; inset). **e–h**, Close-ups of the bilateral habenula map with the Brainstem Navigator masks outlined: LC (**e**), DR (**f**), VTA (**g**) and SN (**h**). **i**, Seed-based connectivity of the 4 mm ACC sphere at the same threshold, with close ups at each nucleus. Color bars indicate TFCE-corrected t values (two-sided). ACC, anterior cingulate cortex; LC, locus coeruleus; DR, dorsal raphe; VTA, ventral tegmental area; SN, substantia nigra.

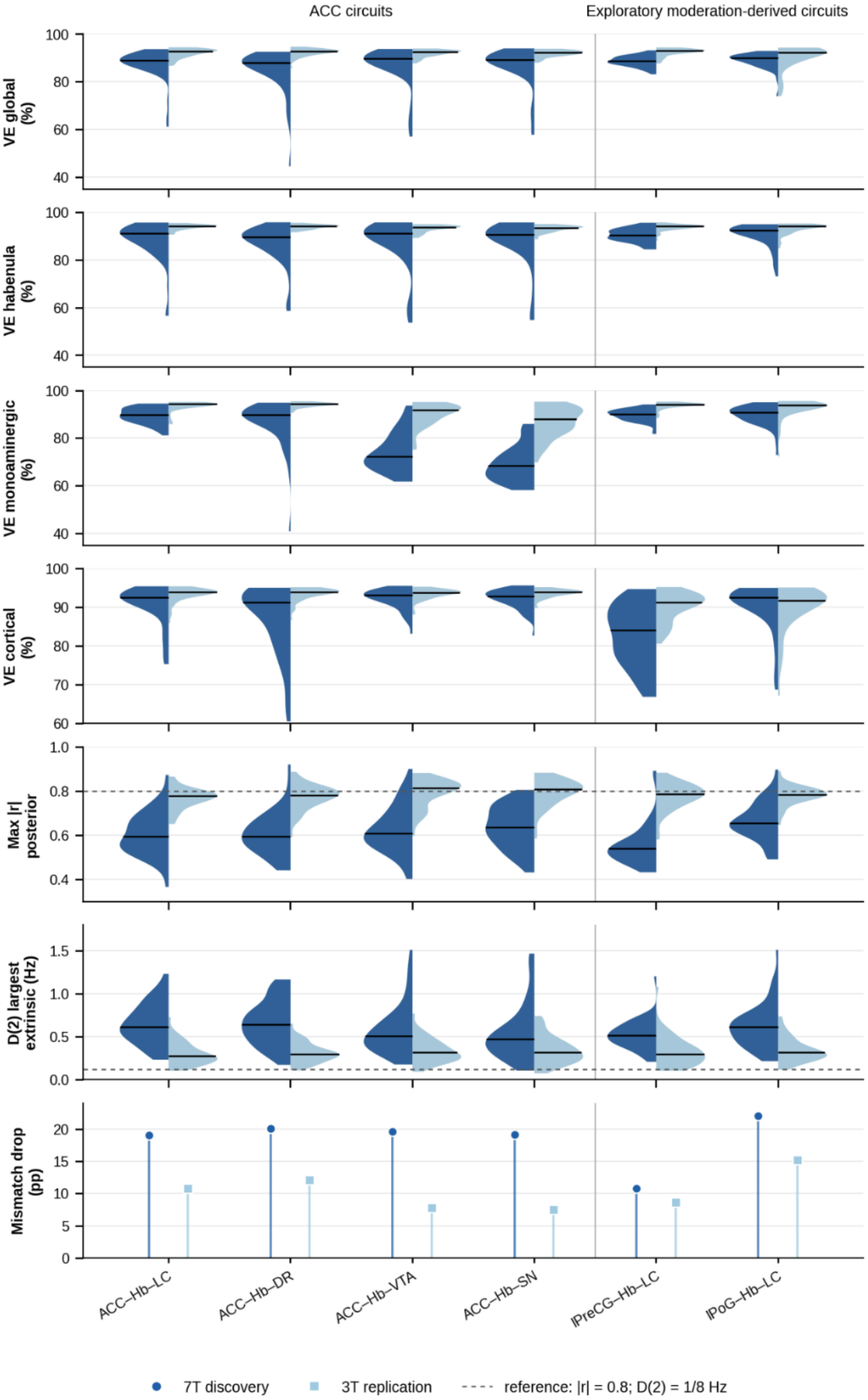


**Figure S3. Model fit diagnostics across circuits and cohorts.** Diagnostics for all spDCMs in the 7T discovery and 3T replication cohorts (n = 50 each). Variance explained, $VE = 100 \cdot \Sigma|H|^2 / (\Sigma|H|^2 + \Sigma|R|^2)$, where H and R are the predicted and residual cross-spectral densities summed over the 32 fitted frequency bins. Cross-subject mismatch indicates whether a fit captures participant-specific structure. Each participant's model predicted the cross-spectra of the ten following participants, and the mismatch drop is the difference between the median matched and mismatched VE. Largest connection strength, D(2) of spm_dcm_fmri_check, is the largest absolute posterior expectation among the extrinsic connections of each participant before Bayesian model reduction; SPM recommends that at least one connection reach 1/8 Hz. Posterior correlation is the largest absolute correlation between coupling parameters in each participant's posterior; high values indicate parameters that cannot be estimated separately. Dashed lines mark the reference values for the posterior correlation ($|r| = 0.8$) and for D(2) (1/8 Hz).

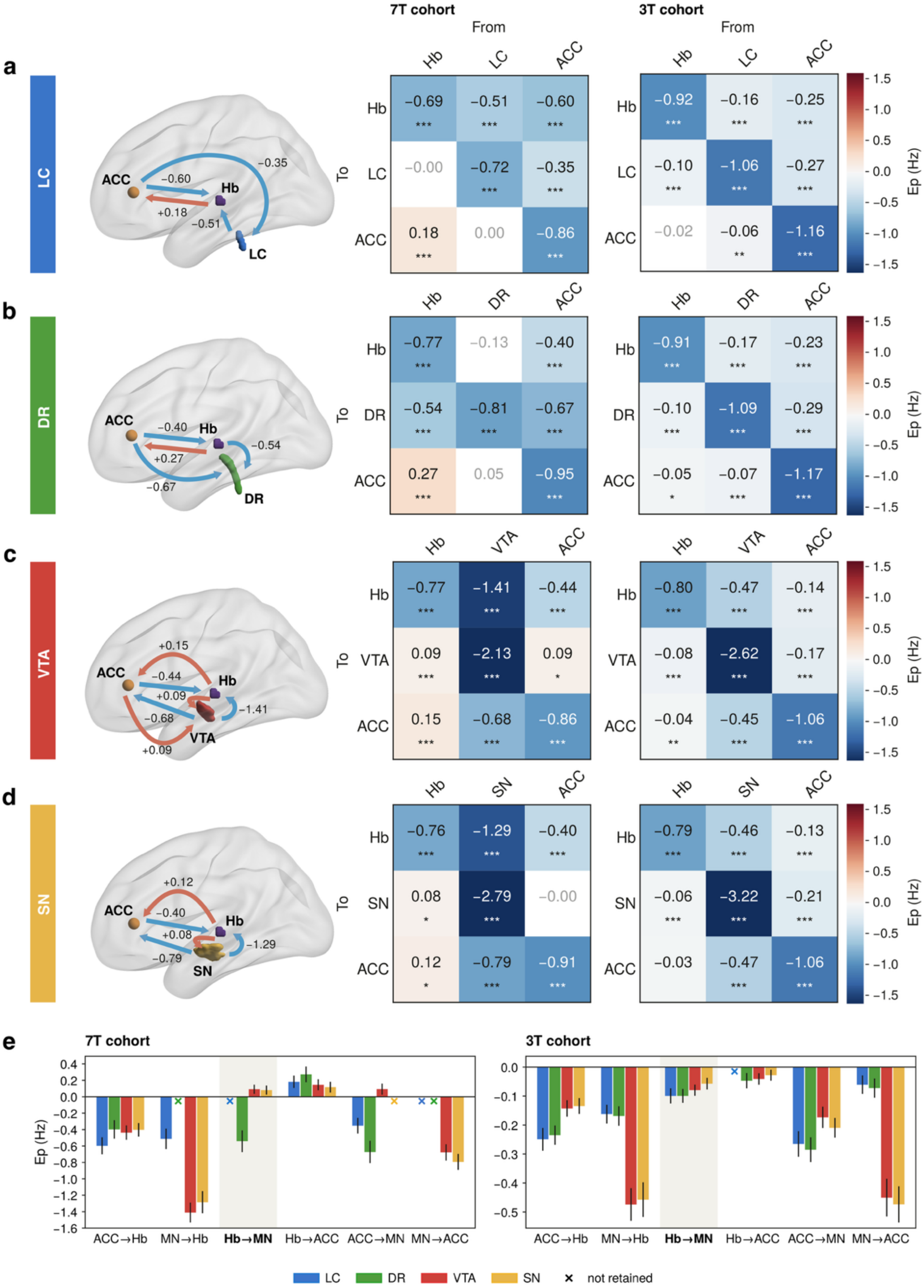


**Figure S4. Effective connectivity in the a priori ACC circuits under the fully connected model.** The four circuits of Figure 2, re-estimated with the habenula-to-cortex connection included: the locus coeruleus (a), the dorsal raphe (b), the ventral tegmental area (c) and the substantia nigra (d). Layout and conventions as in Figure 2, except that arrow color follows the color scale and e shows the six estimable connections. Values and model evidence are listed in Table S3. Hb, habenula; ACC, anterior cingulate cortex; LC, locus coeruleus; DR, dorsal raphe; VTA, ventral tegmental area; SN, substantia nigra; MN, monoaminergic nucleus.
